# Metformin-mediated AMPK activation improves cardiac function in the failing heart by inhibiting O-GlcNAcylation

**DOI:** 10.64898/2026.12.18.775094

**Authors:** J. Dontaine, N. Fourny, L. Guilbert, E. Vanni, E.P. Daskalopoulos, H. Esfahani, M. Martin, D. Vertommen, B. Lauzier, B. Viollet, L. Gatto, A. Marino, C. Beauloye, S. Horman, L. Bultot, L. Bertrand

## Abstract

Myocardial hypertrophy is a common precursor of heart failure (HF). Previous studies revealed that progression towards maladaptive cardiac remodelling is associated with excessive protein O-GlcNAcylation, a posttranslational modification driving numerous pathophysiological processes in the heart. We recently showed that AMP-activated protein kinase (AMPK) prevents cardiac hypertrophy development by reducing protein O-GlcNAcylation. However, whether AMPK activation is also able to reverse established cardiac hypertrophy remains unknown. In this study, we provide evidences that AMPK activation not only prevents, but reverses cardiomyocyte hypertrophy by reducing O-GlcNAcylation. More importantly, we demonstrate that AMPK activator metformin decreases O-GlcNAcylation *in vivo* and drastically improves cardiac function in pressure-overload-induced hypertrophic mice induced. Finally, using comparative O-GlcNAc proteomic (or O-GlcNAcylomic), we report numerous O-GlcNAc-modified proteins potentially mediating the beneficial action of AMPK in the heart. Taken together, these findings suggest that reducing cardiac O-GlcNAcylation may represent a successful therapeutic approach in the treatment of HF.

**Graphical abstract:** AMPK-mediated inhibition of O-GlcNAcylation protects the failing heart.
**a.** Cardiac hypertrophy induced by pressure overload (TAC) leads to heart failure after 3 weeks and is associated with an increase in cardiac protein O-GlcNAcylation. Mice treated by Metformin present a reduction in O-GlcNAcylation level allowing the rescue of cardiac function, while non-treated mice maintain O-GlcNAcylation level and have worsening of cardiac dysfunction. Metformin succeed to improve cardiac function only in WT mice and not in AMPKα2 mice demonstrating the pivotal role of AMPK activation in the protective effect observed in this study. **b.** Analysis by mass spectrometry of O-GlcNAcylated proteins in response to TAC. Multiple pathway displayed increase in protein O-GlcNAcylation such as: oxidative phosphorylation, glucose metabolism, mitochondrial regulation, myofibrils, mRNA processing, microtubules dynamic, proteasomal degradation, actin regulation, lipids metabolism, intracellular signaling, TCA cycle.

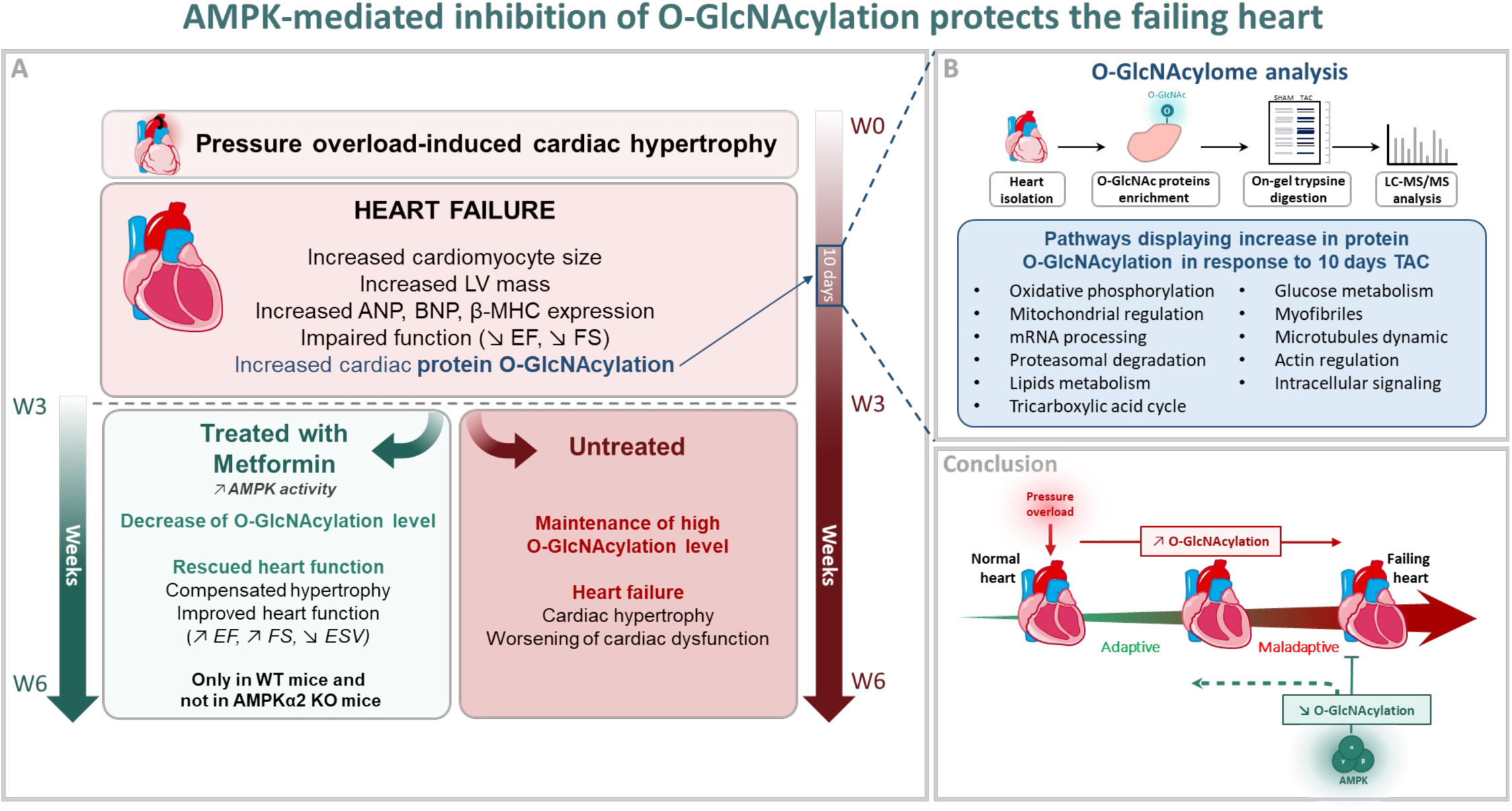

## 1. INTRODUCTION

Myocardial hypertrophy is an adaptive mechanism triggered in response to hemodynamic load alteration, which can result from mechanical or neurohormonal stresses^1^. At first, this hypertrophic growth is essential for the maintenance of cardiac output and preservation of healthy heart function. However, sustained pressure overload such as caused by hypertension or aortic stenosis eventually leads to the development of pathological cardiac hypertrophy, a risk factor for heart failure (HF) and other cardiac events^2^. This maladaptive cardiac remodelling is complex and involves many structural and metabolic changes, including increased reliance on glucose-based metabolism^3,4^. Extensive researches in the last decade revealed that O-GlcNAcylation, a glucose-derived posttranslational modification of proteins, plays a crucial role in the development of cardiac hypertrophy and its progression towards HF^5–7^.

O-GlcNAcylation (O-linked β-N-acetylglucosamine) is an ubiquitous and dynamic posttranslational modification of proteins regulating physiological and pathological processes^8^. This modification consists in the addition of a single O-GlcNAc moiety on serine and threonine residues of intracellular proteins^9^. The hexosamines biosynthetic pathway (HBP), a branch of glycolytic metabolism, is driven by the rate-limiting enzyme glutamine:fructose-6-phosphate aminotransferase (GFAT) to generate the final substrate for protein O-GlcNAcylation, the uridine diphosphate N-acetyl-glucosamine (UDP-GlcNAc). Unlike phosphorylation which depends on multiple kinases and phosphates, the cycling of O-GlcNAcylation is regulated by a single pair of enzymes: the O-GlcNAc transferase (OGT) and β-N-acetylglucosaminidase (OGA), which respectively catalyse the addition and removal of O-GlcNAc moiety^10^. Besides the physiological role of O-GlcNAcylation, atypical O-GlcNAcylation was shown to be the driving force in pathologies such as cancers and cardiovascular diseases (CVDs)^8^.

In the heart, protein O-GlcNAcylation is indispensable for the development and maintenance of cardiac function, the deletion of either OGA or OGT leading to high incidence of neonatal lethality^11,12^. However, excessive protein O-GlcNAcylation is suggested to contribute to the development of many CVDs in human and animal models, including diabetic cardiomyopathy, cardiac hypertrophy and HF^13–17^. With the same idea, sustained elevation of O-GlcNAc levels has been shown to cause severe myocardial dysfunction and dilated cardiomyopathy^18,19^. Because this prolonged O-GlcNAc stimulation is thought to contribute to the adverse outcome of HF, previous works have argued that blockade of O-GlcNAcylation is sufficient to prevent pathological cardiac remodelling^9,19–22^.

AMPK is well-known key player in the prevention of cardiac hypertrophy development due to its ability to inhibit various anabolic pathways such as protein synthesis^23,24^. Increasing evidences indicate that AMPK activation with various AMPK activators prevents cardiomyocyte hypertrophy induced by phenylephrine (PE) *in vitro*^23,25–27^; or myocardial hypertrophy induced by transverse aortic constriction (TAC) and isoproterenol/Angiotensin II treatments in rodents^28–32^. Importantly, metformin significantly attenuates maladaptive remodelling of the left ventricle (LV) and improves cardiac function in similar models of cardiac hypertrophy and HF^33–37^. In our group, we provided evidences that AMPK activation is able to prevent cardiac hypertrophy predominantly by inhibiting global protein O-GlcNAcylation, both *in vitro* using AMPK activator A769662 and *in vivo* with metformin^38^.

Preclinical studies aforementioned promote AMPK activation prior to cardiac hypertrophy development, which greatly diverge from clinical reality where patients are diagnosed with established myocardial hypertrophy or HF. To better fit with this reality, the present study was undertaken to assess whether AMPK activation is able to reverse established cardiac hypertrophy and potentially attenuate maladaptive cardiac remodelling leading to HF. Here, we report that AMPK activation using different AMPK activators (991, A769662, Phenformin, AICAr) is not only able to prevent, but to reverse cardiomyocyte hypertrophy in cultured neonatal rat cardiomyocytes (NRVM) through the inhibition of O-GlcNAcylation. More importantly *in vivo*, we demonstrate that AMPK activation by metformin drastically improves LV functions without affecting cardiac hypertrophy in TAC-induced WT hypertrophic mice, but not in AMPK alpha two deficient mice (AMPK α2 KO). Finally, using comparative O-GlcNAc proteomic (or O-GlcNAcylomic), we provide evidence of numerous O-GlcNAcylated cardiac proteins likely to explain, at least in part, the deleterious impact of excessive O-GlcNAcylation in the heart and we further propose a potential mechanism mediating the beneficial action of AMPK activation. Taken together, our results suggest that attenuating cardiac O-GlcNAcylation could be a novel therapeutic strategy in the treatment of hypertrophy mediated-HF.

## 2. RESULTS

### AMPK activation by 991 prevents NRVM hypertrophy by decreasing O-GlcNAcylation

991 compound is a direct allosteric activator of AMPK. We first assessed its ability to activate AMPK signalling in NRVM, using increasing concentrations of 991 (1 nM to 10 µM). We showed that 991 significantly increases the phosphorylation of AMPK classical substrate acetyl-CoA carboxylase (ACC) (**Figure 1.a**). However, AMPK phosphorylation was only visible at higher concentrations of 991, suggesting that ACC phosphorylation is a more sensitive read-out of AMPK activation by 991 in cardiomyocytes due to the predominant allosteric action of 991 on AMPK.

**Figure 1:**
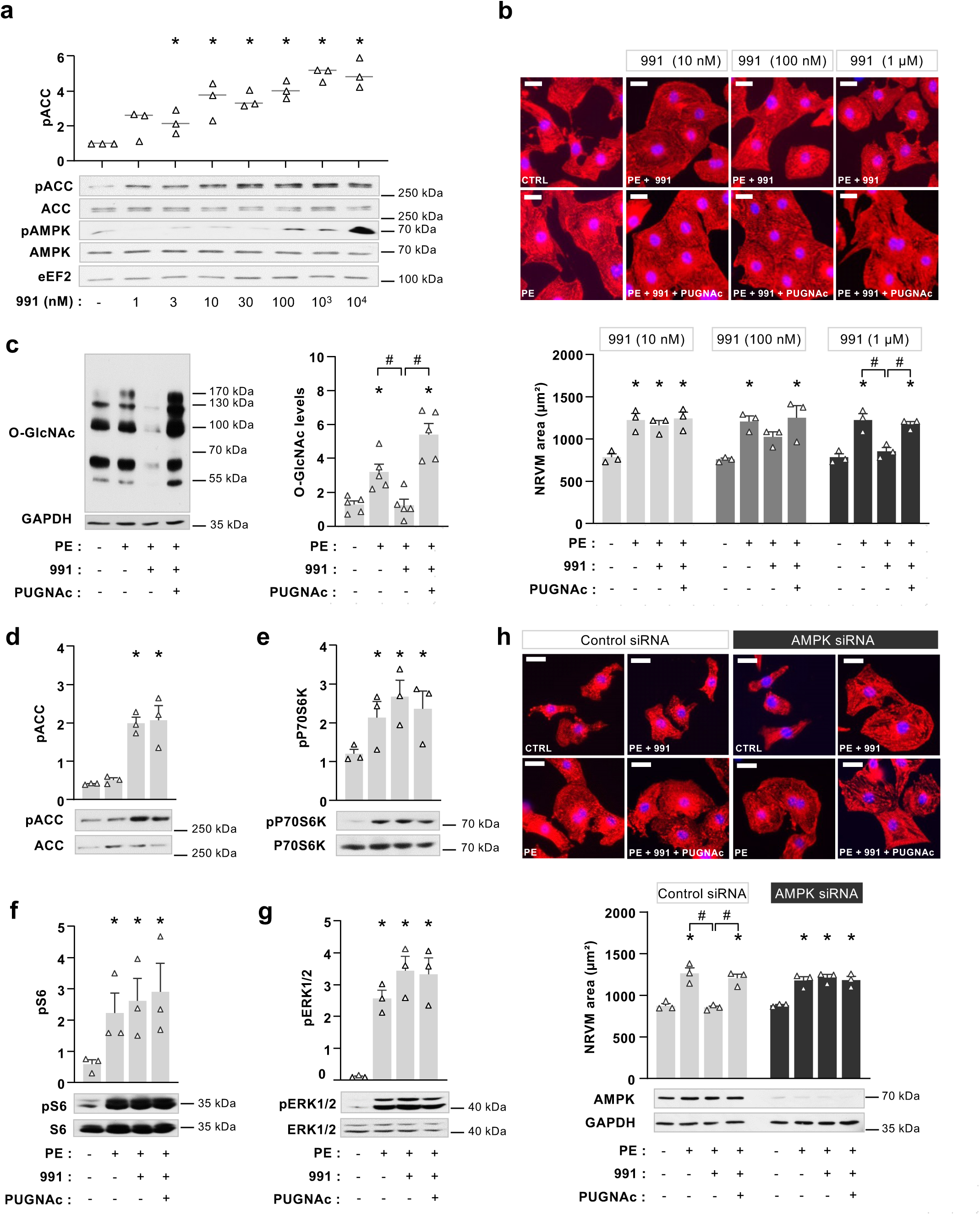
AMPK activation by 991 prevents NRVM hypertrophy by decreasing O-GlcNAcylation. NRVM were treated with or without phenylephrine (PE, 20 µM) in the presence or absence of different concentrations of 991 and PUGNAc (50 µM) for 24h. **a** Representative immunoblot of AMPK^Thr172^ and quantification of ACC^Ser79^ phosphorylation with increasing concentrations of 991. N=3. **b-c** Representative images and quantification of cardiomyocyte area evaluated after α-actinin immunostaining. Scale bar, 20 µm. N=3. **c** Representative immunoblot and quantification of protein O-GlcNAcylation levels. N=5. **d** Representative immunoblot and quantification of ACC^Ser79^ phosphorylation. N=3. **e** Representative immunoblot and quantification of P70S6K^Thr389^ phosphorylation. N=3. **f** Representative immunoblot and quantification of S6^S235/236^ phosphorylation. N=3. **g** Representative immunoblot and quantification of ERK^Thr202/Tyr204^ phosphorylation. N=3. **h** Representative images and quantification of cardiomyocyte area evaluated after α-actinin immunostaining in presence of non-targeting siRNA (control siRNA) or AMPKα1/α2 siRNA (AMPK siRNA) for 66 h prior cells treatment. Scale bar, 20 µm. N=3. Data are mean ± s.e.m and were analyzed using One-way ANOVA followed by Bonferroni post-test in (**a,c,d-g**) or Two-way ANOVA followed by Bonferroni post-test in (**b,h**). *p<0,05 vs. corresponding untreated cells, ^#^p<0,05 vs. corresponding condition. eEF2 and GAPDH were used as loading controls.

We next tested the ability of 991 to prevent NRVM hypertrophy by co-treating cardiomyocytes with 20 μM of the pro-hypertrophic agent phenylephrine (PE) for 24h in the presence or absence of different concentrations of 991 (10 nM, 100 nM or 1 μM). As evaluated by α-actinin immunostaining, PE induces a significant increase in cell size, which is reduced in a dose-dependent manner by co-treatment with 991 (**Figure 1.b**). Because 991 completely prevents PE-induced cardiomyocyte hypertrophy only with the highest concentration of 991 (1μM), we chose this concentration for the next investigations.

In line with previously published data^38^, PE-induced cardiomyocyte hypertrophy correlates with increased protein O-GlcNAcylation (**Figure 1.c**). Interestingly, this increase in O-GlcNAcylation is completely blunted following AMPK activation by 991, which is nicely correlated to the anti-hypertrophic action of 991.

To confirm the key role of O-GlcNAcylation in the anti-hypertrophic action of 991, NVRM were co-treated with O-(2-acetamido-2-deoxy-D-glucopyranosylidene)amino N-phenyl carbamate (PUGNAc), an OGA inhibitor. As represented in **Figure 1.c**, PUGNAc efficiently increases O-GlcNAc levels (5-fold vs. control cells), preventing the reduction in O-GlcNAc levels induced by 991 under PE-treatment. More importantly, maintaining high O-GlcNAc levels with PUGNAc remarkably counteracts the anti-hypertrophic action of 991, demonstrating the key role of O-GlcNAcylation in this effect (**Figure 1.b**). To rule out the possibility that the blockage of the anti-hypertrophic effect of AMPK was simply the result of a decrease in AMPK activation, we evaluated ACC phosphorylation in the presence of PUGNAc and showed that enhanced O-GlcNAc levels do not impact AMPK activation in NRVM (**Figure 1.d**).

### AMPK prevents NRVM hypertrophy independently of classical AMPK targets

We next examined downstream targets of AMPK known to be involved in cardiac hypertrophy development. In NRVM, PE increases P70S6K phosphorylation at its activating site Thr389 and S6 phosphorylation at Ser235/236 (**Figure 1.e-f**). We also reported a phosphorylation of ERK1/2 isoforms at their dual activating phosphorylation sites Thr202/Tyr204 (**Figure 1.g**). Interestingly, while 991 fully prevents cardiomyocyte hypertrophy, no decrease in the phosphorylation state of these classical AMPK targets were observed, suggesting that none of these pathways contribute to the anti-hypertrophic action of 991 (**Figure 1.e-g**).

Because O-GlcNAc levels were suggested to be dependent on extracellular glucose concentration and NRVMs are maintained in high glucose (25 mM) medium, we evaluated the putative action of 991 on hypertrophied adult rat ventricular myocytes (ARVM) incubated in the presence of 5 mM glucose. Interestingly, PE-induced ARVM hypertrophy is totally blunted by 991-mediated AMPK activation and is correlated to a reduction in O-GlcNAc levels (**Supplementary Figure S1.a-b**). In addition, co-treatment of ARVM with PUGNAc abolishes the anti-hypertrophic action of 991 on cell size, ruling out any unspecific effects due to glucose availability in the medium. As demonstrated in NRVM, AMPK activation by 991 does not reduce P70S6K, S6 and ERK1/2 phosphorylation induced under PE-treatment, indicating again that the decrease in O-GlcNAcylation is potentially the main mechanism contributing to the anti-hypertrophic effect of 991 (**Supplementary Figure S1.c-f**).

To rule out a possible AMPK-independent action of 991 on cardiomyocyte hypertrophy and O-GlcNAc regulation, both AMPKα1 and AMPKα2 catalytic subunits were knocked-down with small interfering RNA (siRNA) (**Figure 1.h**). Interestingly, AMPK α1/α2 deletion completely prevents the anti-hypertrophic action of 991, its deletion being similar regardless of the treatment, confirming that 991-mediated inhibition of NRVM hypertrophy is an AMPK-dependent mechanism. Taken altogether, these results in NRVM provide good evidence that 991-mediated AMPK activation can effectively inhibit cardiomyocyte hypertrophy by lowering global protein O-GlcNAcylation.

### AMPK activation reverses NRVM hypertrophy by decreasing O-GlcNAcylation

Because of the impossibility of establishing preventive treatment with AMPK activators and better fit with the clinical reality found in patients, we sought to look at the ability of AMPK activation to reverse cardiomyocyte hypertrophy phenotype once already established. For this purpose, we performed similarly *in vitro* studies in NRVM where AMPK was activated by 991 24h after the induction of cardiomyocyte hypertrophy with PE (**Figure 2.a**). Interestingly, 991 can effectively reduce cell area when added 24h after PE-induced cardiomyocyte hypertrophy development to going back to phenotype closer to non-hypertrophic cells (**Figure 2.b**). As for prevention, co-treatment with O-GlcNAc inducer PUGNAc completely abolishes the anti-hypertrophic action of 991, demonstrating the key role O-GlcNAcylation in this effect. Next, using siRNA-mediated AMPK α1/α2 knockdown, we demonstrated that the ability of 991 to reverse cardiomyocyte hypertrophy development and to lower O-GlcNAc levels is fully dependent on AMPK (**Figure 2.c**).

**Figure 2:**
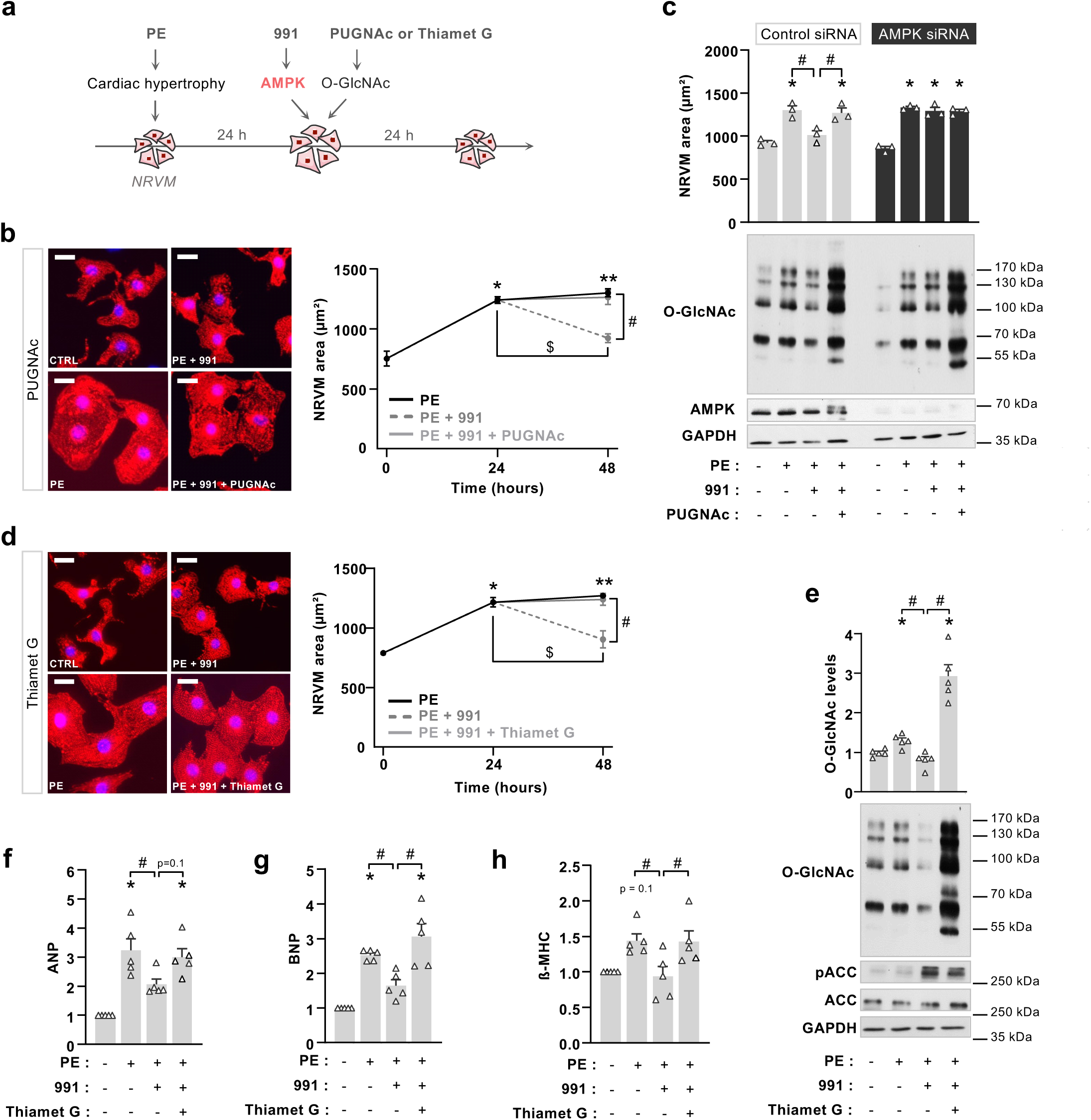
991 compound reverses NRVM hypertrophy by decreasing O-GlcNAcylation. **a** NRVM were treated with or without phenylephrine (PE, 20 µM) for 24h prior AMPK activation with 991 compound (1 µM) and PUGNAc (50 µM) or Thiamet G (30 nM) for an additional 24h period. **b,d** Representative images and quantification of cardiomyocyte area evaluated after α-actinin immunostaining. Scale bar, 20 µm. N=3. **c** Quantification of cardiomyocyte area and representative immunoblot of protein O-GlcNAcylation levels in presence of non-targeting siRNA (control siRNA) or AMPKα1/α2 siRNA (AMPK siRNA) for 66 h prior cells treatment. N=3. **e** Representative immunoblot and quantification of protein O-GlcNAcylation levels. N=5. **f-h** mRNA expression of ANP (**f**), BNP (**g**) and β-MHC (**h**) genes. N=5. Data are mean ± s.e.m and were analyzed using One-way ANOVA followed by Bonferroni post-test in (**e-h**) or two-way ANOVA followed by Bonferroni post-test in (**b-d**). *p<0,05 vs. corresponding untreated cells, #p<0,05 vs. corresponding condition. GAPDH was used as loading control.

To go further, we performed similar studies with other and less recent AMPK activators such as AICAR, Phenformin and A769662. Remarkably, all three compounds were able to reserve NRVM hypertrophy development (**Supplementary Figure S2.a; S3.a and c**). Again, this reduction in cell size is correlated to a decrease in O-GlcNAc levels and is prevented by the addition of OGA inhibitor PUGNAc (**Supplementary Figure S2.b; S3.b and d**)), demonstrating no dependency to the AMPK activator used. As for 991 compound, A769662 also exerts its anti-hypertrophic action through AMPK (**Supplementary Figure S2.c**).

Because we may have some concerns about the specificity of PUGNAc for OGA, we performed similar experiments with the novel, potent and selective OGA inhibitor Thiamet G. As represented in **Supplementary figure S4**, Thiamet G is already effective at 30 nM and does not induce an increase in cell size when administrated to cardiomyocytes alone, showing that the increase in O-GlcNAc levels is not sufficient to induce cardiac hypertrophy by itself. However, when incubated in combination with PE and 991, Thiamet G fully recapitulates the results obtained with PUGNAc, preventing 991-mediated reduction of O-GlcNAc levels (**Figure 2.e**) and abolishing the reduction of cell size induced by 991 (**Figure 2.d**). Moreover, the expression of well-known hypertrophic markers such as the atrial natriuretic peptide (ANP), brain natriuretic peptide (BNP) and β-myosin heavy chain (β-MHC) were reduced with 991 in comparison to PE-treated cells (**Figure 2.f-h**). Collectively, these results support the idea that 991, but also other AMPK activators, can effectively not only prevent but reverse cardiomyocyte hypertrophy development by decreasing protein O-GlcNAcylation.

To assess whether the pharmacological inhibition of protein O-GlcNAcylation recapitulates AMPK action and reverses cardiomyocyte hypertrophy development, we used the pharmacological GFAT (the rate-limiting step of HBP) inhibitor, DON. As represented in **Supplemental figure S5**, co-treatment with DON induces a drastic drop in protein O-GlcNAcylation in NRVM (**Supplemental figure S5.b**), and is correlated to a significant reduction of PE-induced hypertrophy, perfectly mimicking AMPK activators (**Supplemental figure S5.a**). PUGNAc co-treatment prevents the anti-hypertrophic action of DON, indicating that the effect is related to the modulation of O-GlcNAc levels and it could play an important role in cardiac hypertrophy development in our *in vitro* model.

### AMPK activation by metformin *in vivo* improves cardiac functions by decreasing O-GlcNAcylation

In our *in vivo* experiments, we sought to determine the impact of AMPK activation on established cardiac hypertrophy but, more importantly, on its evolution towards heart failure. For this purpose, we performed a transverse aortic constriction (TAC) on mice to induce cardiac hypertrophy and HF. In our model, less than two weeks of TAC are sufficient to induce significant cardiac hypertrophy, characterized by an increase in total LV mass (**Figure 3.a**), LV posterior wall (LVPW) (**Figure 3.b)** and inter-ventricular septum (IVS) (**Figure 3.c**) compared to control mice (SHAM). As seen in **Figure 3**, this cardiac growth tends to slightly increase at 6 weeks post-TAC. Interestingly, cardiac O-GlcNAc levels also rise rapidly in TAC animals to reach significant levels at 10 days post-TAC (2 fold *vs.* SHAM), and are still maintained after 6 weeks (**Figure 3.d-e**). To note, this increase in O-GlcNAcylation was not related to any changes in OGT or OGA protein expression, but to a slight increase in GFAT 2 protein expression (**Figure 3.f-h**).

**Figure 3:**
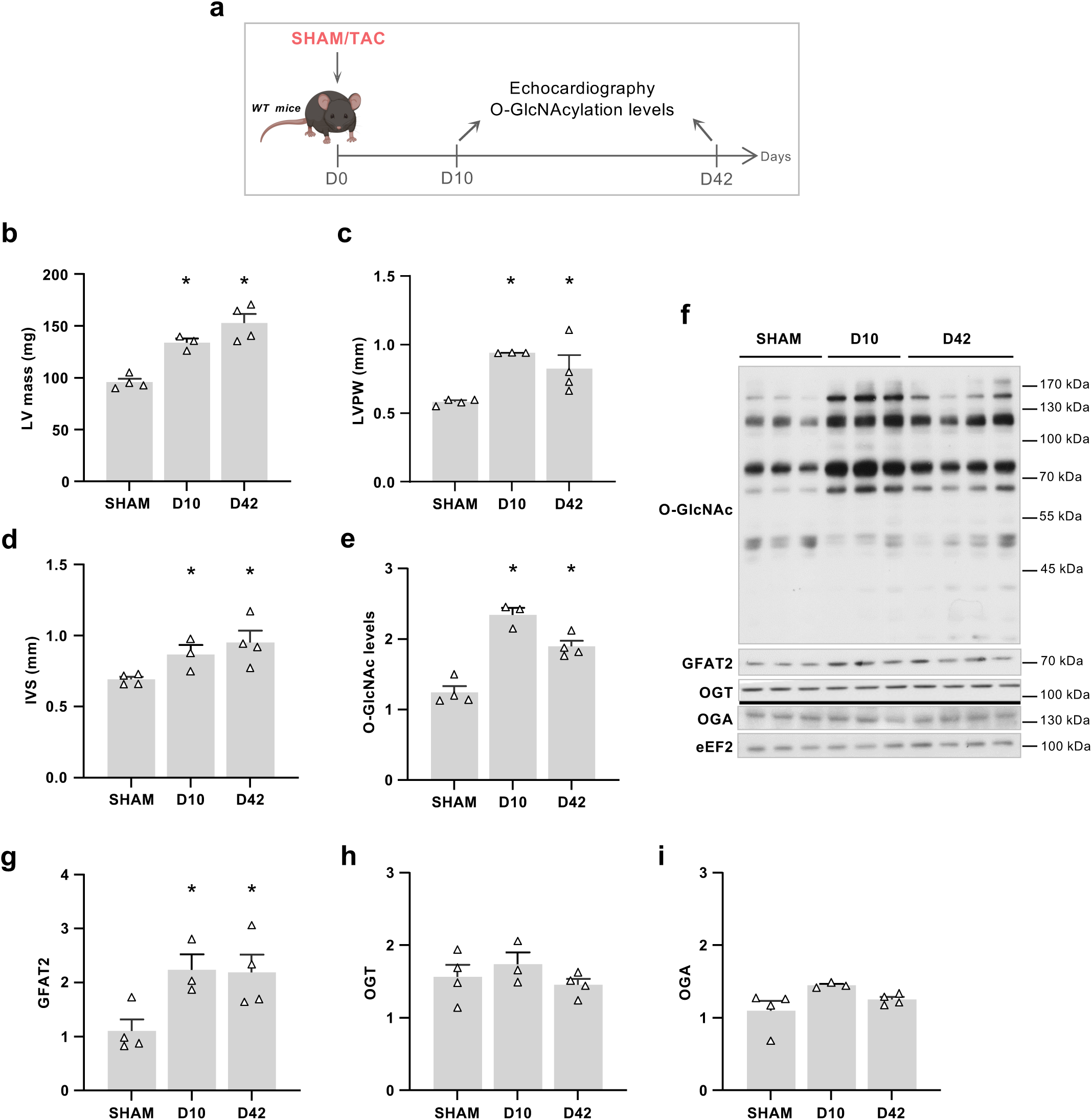
O-GlcNAc levels rapidly increase during cardiac hypertrophy. **a** WT mice underwent sham surgery (SHAM) or trans-aortic constriction surgery (TAC) for 10 (D10) or 42 days (D42). **b** Evaluation of LV mass by echocardiography. N=3-4. **c** Evaluation of the left ventricle posterior wall (LVPW) in end-diastole. N=3-4. **d** Evaluation of the inter-ventricular septum in end-diastole (IVS). N=3-4. **e** Quantification of cardiac proteins O-GlcNAcylation. N=3-4. **f** Representative immunoblots of cardiac proteins O-GlcNAcylation and GFAT2, OGT and OGA protein total expression. Quantification of GFAT2 (**g**), OGT (**h**), and OGA (**i**) proteins expression N=3-4. Data are mean ± s.e.m and were analyzed using one-way ANOVA followed by Bonferroni post-test. *p<0,05 vs. SHAM. eEF2 was used as loading control.

The impact of AMPK activation on cardiac remodelling was evaluated by daily administration of metformin in the drinking water. To ensure significant cardiac hypertrophy development and elevated O-GlcNAc levels prior to AMPK activation, we chose to begin metformin administration 3 weeks post-TAC and treated part of the TAC cohort for 3 additional weeks (until 6 weeks post-TAC) (**Figure 4.a**).

**Figure 4:**
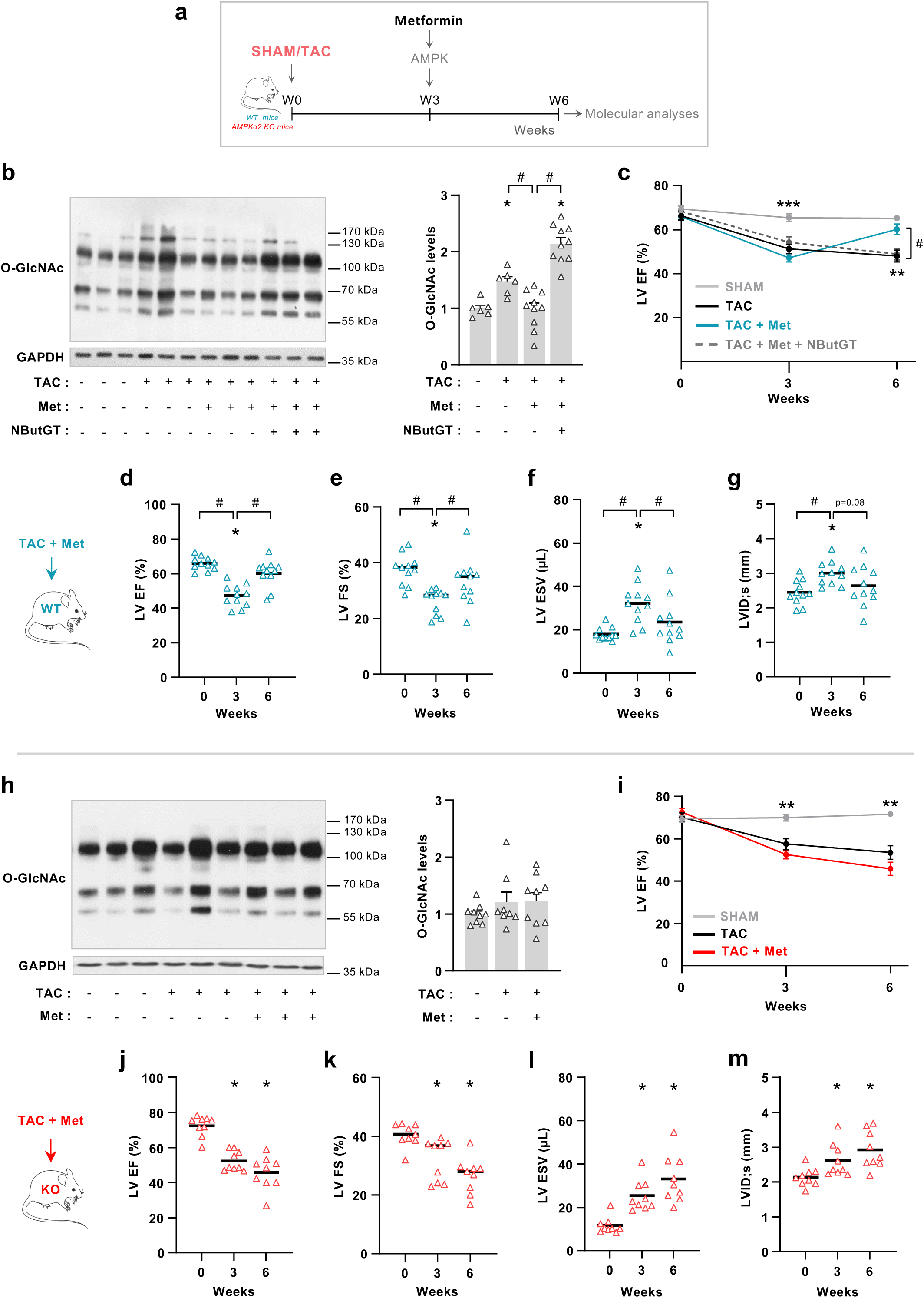
Metformin improves cardiac function by reducing O-GlcNAcylation in WT mice. **a** 3 weeks after SHAM or TAC surgery, WT mice (top panel) and AMPK alpha2 KO (bottom panel) were treated or not with metformin (met, 200 mg/kg/d) in presence or absence of NButGT (50 mg/kg/d) for 3 more weeks. Cardiac function and hypertrophy were evaluated by echocardiography at 0, 3 and 6 weeks. **b,h** Representative immunoblot and quantification of protein O-GlcNAcylation levels N=6-10 in WT (**b**) or N=8-9 KO mice (**h**). **c,i** Evaluation of the ejection fraction (EF). N=9-12 in WT (**c**) or N=7-10 KO mice (**i**). **d,j** Evaluation of the ejection fraction (EF) for the group TAC + Met. N=11 in WT (**d**) or N=9 KO mice (**j**). **e,k** Evaluation of the fractional shortening (FS) for the group TAC + Met. N=11 in WT (**e**) or N=9 KO mice (**k**). **f,l** Evaluation of the End-systolic volume (ESV) for the group TAC + Met. N=11 WT (**f**) or N=9 KO mice (**l**). **g,m** Evaluation of the Left ventricular internal diameter end systole (LVID;s) for the group TAC + Met. N=11. WT (**g**) or N=9 KO mice (**m**). Data are mean ± s.e.m. Data were analyzed using one-way ANOVA followed by Bonferroni post-test in (**b,d-h,j-m**) and two-way ANOVA followed by Bonferroni post-test in (**c,i**). *p<0,05 vs. corresponding SHAM mice. ^#^p<0,05 vs. corresponding condition.

We first assessed by echocardiography different parameters reflecting the efficacy of the cardiac pump over time. Interestingly, TAC mice present a rapid impairment of their cardiac functions at 3 weeks and, more importantly, at 6 weeks post-TAC compared to SHAM, achieving nearly a 30% reduction of the ejection fraction (EF) (**Figure 4.c**). As described in the literature, this decrease in cardiac function is correlated to a rise in cardiac protein O-GlcNAcylation (**Figure 4.b**)^15^.

In line with our *in vitro* data, AMPK activation by metformin in TAC mice is associated with a reduction of cardiac O-GlcNAc levels and is remarkably correlated to a drastic improvement of cardiac functions, as evaluated by the EF (**Figure 4.c-d**) and fractional shortening (FS) (**Figure 4.e**), returning almost to control values. These changes in cardiac function (detailed in **Supplementary Table S1**) are also related to a normalisation of the LV end-systolic volume (LV ESV) (**Figure 4.f**) and LV internal diameter (LV ID) in end-systole (**Figure 4.g**), two parameters also reflecting better management of the cardiac contractile performances.

To further confirm that this improvement of cardiac function following chronic AMPK activation by metformin is dependent on the regulation of global protein O-GlcNAcylation, part of the cohort was co-treated with NButGT (1,2-dideox-y-2′-propyl-α-D-glucopyranoso-[2,1-d]-Δ2′-thiazoline) a specific OGA inhibitor. Like *in vitro*, chronic co-administration of NButGT for 3 weeks leads to enhanced cardiac O-GlcNAc levels, blocking the decrease in O-GlcNAc levels induced by metformin in WT mice (**Figure 4.b**). More importantly, NButGT completely blunted the beneficial action of metformin on cardiac functions, emphasizing the central role of O-GlcNAcylation in this process (**Figure 4.c**).

Nevertheless, since metformin is known to exhibit off-targets effect independent of its action on AMPK, a similar study was conducted in mice deficient the catalytic subunits α2 of AMPK (AMPKα2 KO), the main isoform expressed in the cardiomyocyte. In contrast to WT mice, metformin failed to activate AMPK in the heart of AMPKα2 KO mice (**Supplementary Figure S6**) and O-GlcNAc levels are not affected (**Figure 4.h**), confirming that the modulation of O-GlcNAcylation by metformin is AMPK-dependent. Similarly, metformin failed to restore cardiac functions in AMPKα2 KO mice, as assessed by the EF and FS (**Figure 4.i-k)**. The same tendency is observed with the LV ESV (**Figure 4.l**) and LV ID (**Figure 4.m**), confirming that the beneficial effect of metformin on cardiac functions is mediated by AMPK activation. Since no changes in cardiac O-GlcNAcylation and cardiac function were observed in AMPK deficient mice, the consequences of NButGT treatment were not further evaluated.

### Metformin-induced AMPK activation does not reduce cardiac hypertrophy

In order to understand the improvement of cardiac function mediated by metformin in TAC mice, we first investigated different parameters intimately linked to cardiac hypertrophy. Unexpectedly, metformin treatment does not reduce hypertrophy, as evaluated by measurement of the myocyte cross-sectional area (MSCA) (**Figure 5.a**), LV mass by echocardiography (**Figure 5.b-c**) (detailed in **Supplementary Table S1)**, as well as the expression of hypertrophic markers ANP and BNP (**Figure 5d-e**) in both WT and AMPKα2 KO mice (**Figure 5.g-k**). In other words, AMPK activation by metformin does not seem to prevent the early heart growth in response to TAC, but is efficient for reversing the functional impairment of the myocardium leading to heart failure.

**Figure 5:**
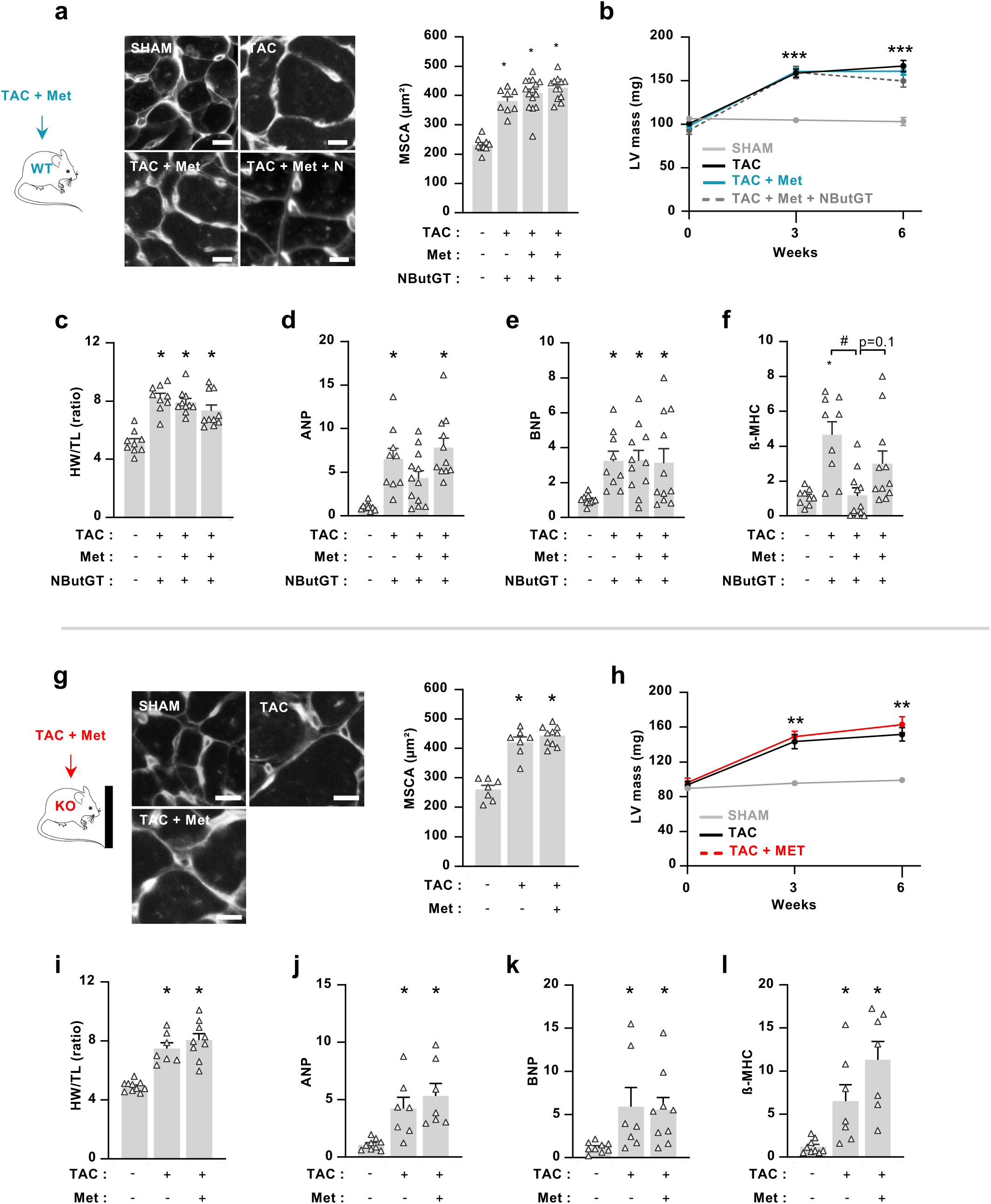
Metformin does not affect compensated cardiac hypertrophy in vivo. 3 weeks after SHAM or TAC surgery, WT mice (top panel) and AMPK alpha2 KO (bottom panel) were treated or not with metformin (met, 200 mg/kg/d) in presence or absence of NButGT (50 mg/kg/d) for 3 more weeks. Representative images and quantification of myocyte cross-sectional area (MSCA) evaluated after WGA staining in WT mouse hearts N=8-12 (**a**) or N=7-10 KO mice (**g**). Evaluation of LV mass by echocardiography at 0, 3 and 6 weeks. N=9-12 in WT mice (**b**) or N=7-10 KO mice (**h**). Left ventricular (LV) mass on tibia length (TL) ratio in WT mice. N=9-12 in WT mice (**c**) or N=7-10 KO mice (**i**). mRNA expression of ANP, BNP or β-MHC genes. N=8-12 in WT mice (**d-f**) or N=7-10 KO mice (**j-l**). Data are mean ± s.e.m and were analyzed using one-way ANOVA in (**a, c-f, g, i-l**) and two-way ANOVA in (**b,h**) followed by Bonferroni post-test. *p<0,05 vs. corresponding SHAM mice.

To go further, we looked at another mechanism intimately associated with maladaptive remodelling of the heart, namely the development of fibrosis. As evaluated by Sirius red staining in **Supplementary Figure S7**, WT mice developed restrained fibrosis after 6 weeks of TAC, suggested to be mainly due to perivascular fibrosis rather than interstitial fibrosis (**Supplementary Figure S7.a**). This mild increase in fibrosis is not significantly reduced upon AMPK activation by metformin, even if a tendency is suggested. In contrast, the expression of fibrosis marker Col1a is decreased with metformin treatment, an observation already reported in the literature (**Supplementary Figure S7.b**)^39^. Because co-treatment with NButGT does not impact the beneficial action of metformin on fibrosis, this suggest that the reduction of cardiac fibrosis is not the main mechanism responsible for the improvement of cardiac function in WT mice, and is not mediated by changes in O-GlcNAc levels in our model.

*In vivo* data point to an improvement of the systolic function, thus we hypothesized that the intrinsic contractility of cardiomyocytes could be responsible for the better management of heart function. In line with this theory, the expression of the low-isoform β-MHC, partly reflecting cardiac contractility, is reduced upon metformin treatment in WT mice and upregulated by the administration of NButGT, suggesting a potential link between O-GlcNAcylation and the intrinsic contractile performance of the cardiomyocyte (**Figure 5.f**).

### O-GlcNAcylated proteins in cardiac hypertrophy and heart failure

Because the beneficial action of metformin on cardiac function is abolished in NButGT-treated mice, this suggests an essential role of O-GlcNAcylation in the apparition of myocardial dysfunctions.

In order to identify O-GlcNAcylated proteins differentially modulated in cardiac hypertrophy, we performed an immunoprecipitation (IP) of O-GlcNAcylated proteins and a mass spectrometry (O-GlcNAcylomic) to identified them. We compared O-GlcNAc profiles from control (SHAM) and hypertrophic mice 10 days post-TAC, the timing revealing the greatest increase in cardiac O-GlcNAc levels (**Figure 3**). As shown in **Figure 6.a**, the increase in cardiac protein O-GlcNAcylation is still preserved after IP and thanks to mass spectrometry, we were able to identify nearly 3000 proteins from heart tissue samples. We detected a large subset of proteins differentially O-GlcNAcylated between SHAM and TAC groups (**Figure 6.b**), including TnT (**Figure 6.c**) and TnI (**Figure 6.d**). To validate our O-GlcNAcylomic data, an immunoprecipitation of O-GlcNAcylated proteins was performed on lysates from SHAM and TAC mice using anti-O-GlcNAc RL2 antibody. Tthe resulting immunoprecipitates were probed with antibodies directed against TnT and TnI proteins. As shown in **Figure 6.e-f**, O-GlcNAcylation of TnT and TnI is strongly induced following TAC, without any changes in total protein abundance, suggesting that O-GlcNAc-modified proteins are actually increased in response to TAC.

**Figure 6:**
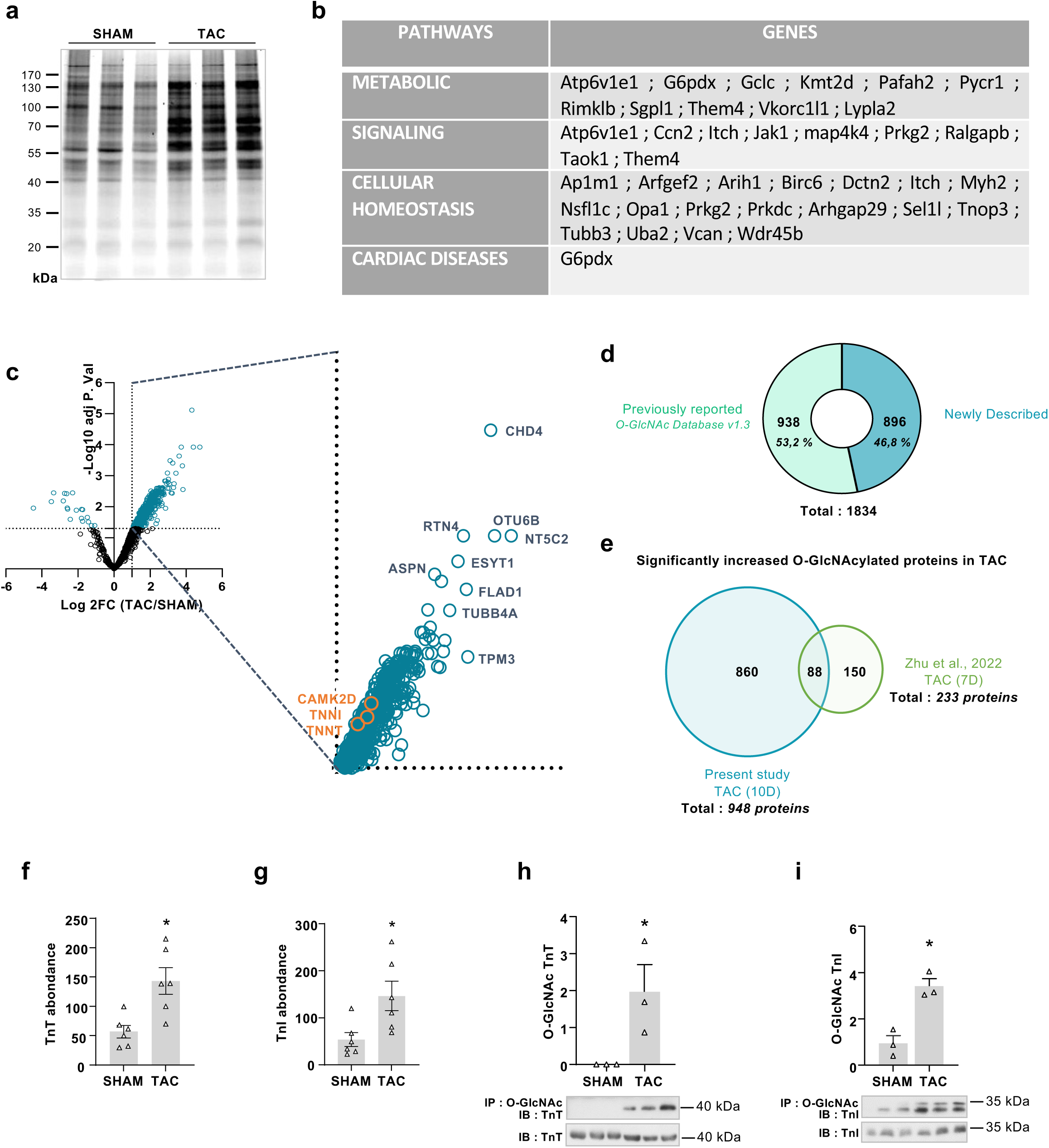
Impact of TAC-induced cardiac hypertrophy on protein O-GlcNAcylation. 10 days after surgery, hearts from SHAM and TAC mice were processed in O-GlcNAcylomic analysis. **a** Representative O-GlcNAc profile revealed by fluorescence at the wavelength of TAMRA (570 nm) after immunoprecipitation of TAMRA-labelled O-GlcNAc proteins by click-it chemistry. N=3. **b** Characterization of pathways enriched in proteins exclusively identified in TAC mice. Functional enrichment analysis of KEGG pathways (TAC 10 days). **c** Volcano plot analysis showing the impact of TAC on O-GlcNAcylation of cardiac proteins. Blue and orange (adjusted p-value (q) < 0.05) dots represent individual proteins significantly affected in response to TAC. N= 6 biological replicates. Statistical analysis was assessed using a linear regression model (empirical Bayes methods) followed by the Benjamini-Hochberg FDR procedure. **d** Diagram showing the proportion of proteins newly described as O-GlcNAcylated in our O-GlcNAcylomic analysis, in comparison to the O-GlcNAc Database v1.3 (https://www.oglcnac.mcw.edu/). **e** Venn diagram illustrating the common and particular O-GlcNAcylated proteins significantly increased in TAC from the present and Zhu et al. studies. **f** Abundance of O-GlcNAcylated form of TnT in response to TAC (vs. SHAM), detected by mass spectrometry. N=6. **g** Representative immunoblot and quantification of Troponin T (TnT) before (lower panel) and after (upper panel) immunoprecipitation with anti-O-GlcNAc antibody from cardiac lysates from SHAM and TAC mice. N=3. **h** Abundance of O-GlcNAcylated form of TnI in response to TAC (vs. SHAM), detected by mass spectrometry. N=6. **i** Representative immunoblot and quantification of Troponin I (TnI) before (lower panel) and after (upper panel) immunoprecipitation with anti-O-GlcNAc antibody from cardiac lysates from SHAM and TAC mice N=3.

To maximise stringency, only proteins reliably detected in all experimental replicates from SHAM and TAC conditions were considered. Therefore, a total of 1755 proteins were identified, of which 877 were significantly increased (adjusted p-value (q) < 0.05) in the hypertrophied heart, reflecting a potential increase in their O-GlcNAc status. Because expression of proteins is likely to vary during disease development, total protein expression analysis by mass spectrometry has also been performed.

According to « The O-GlcNAc Database (v1.3) », half of proteins detected in our O-GlcNAcylomic were already known to be O-GlcNAcylated (**Figure 6.g**). However, it is important to note that in the model of TAC our analysis provides new information in comparison to previous studies. Indeed, Zhu and colleagues reported 233 O-GlcNAcylated proteins that were significantly increases in response to TAC, while we report here 877 proteins (**Figure 6.h**), giving us a larger view of the pathways that could be implicated in the disease development.

Based on these O-GlcNAcylomic results, the different cellular processes targeted by O-GlcNAcylation during pathological cardiac remodelling were investigated. For this analysis, we only selected proteins displaying increased abundance (supposedly O-GlcNAcylation) in response to TAC, thus 877 entries. We reveal a great homogeneity between TAC samples, notably an increased O-GlcNAcylation of numerous proteins related to cardiac metabolism and cardiac diseases (Heat maps; **Figure 7.a**) or other processes (**Supplementary Figure 8**).

**Figure 7:**
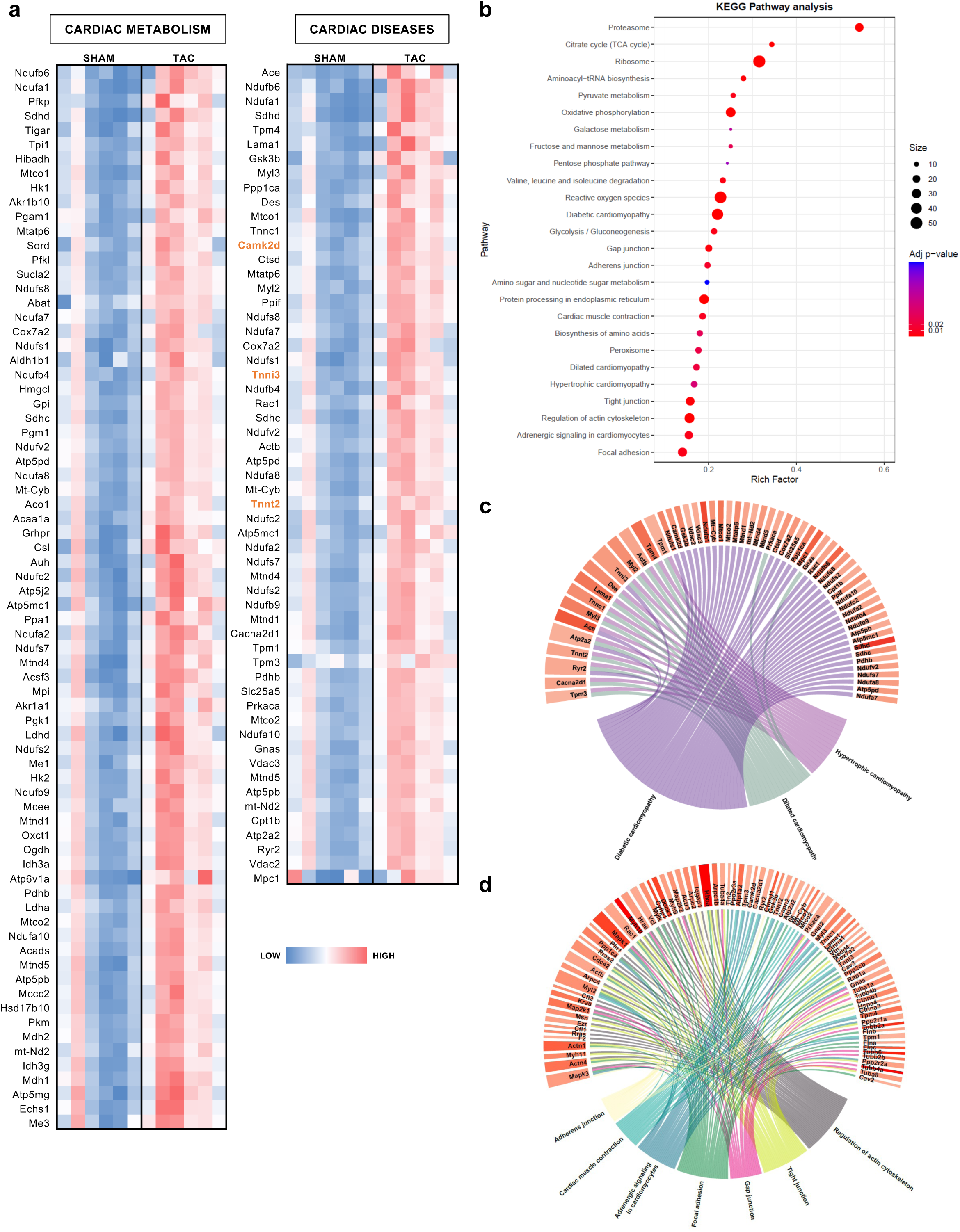
Characterization of cardiac proteins displaying increased O-GlcNAcylation in response to TAC. **a** Heat maps of O-GlcNAcylated proteins differentially expressed between SHAM and TAC mice and related to cardiac metabolism or cardiac diseases. Functional enrichment analysis of over-represented KEGG pathways was used to generate heat maps (N=6). **b** Characterization of pathways enriched in response to TAC in hearts. Functional enrichment analysis of over-represented KEGG pathways in TAC (10 days) vs SHAM was performed using g:Profiler. Proteins were imputed in g:Profiler in ordered query, with decreasing q value and threshold set at q < 0.05. The maximum size of functional categories was set at 250 to filter out large annotations providing limited interpretative value. The g:SCS algorithm was used for multiple hypothesis testing corrections (q < 0.1). Enrichment is expressed as the number of proteins observed for a given pathway term and color indicates the level of significance. Non-relevant disease-associated or tissue-specific pathways were withdrawn from the panel. **c** Chord diagram of KEGG pathway enrichment. KEGG enrichment chord diagram shows the corresponding relationship among the target proteins, the annotation, and enrichment; the left is protein, and log 2 FC is displayed from top to bottom. When log 2 FC > 0, the larger the log 2 FC is, the greater the differential expression of up-regulated protein is; when log 2 FC < 0, the smaller the log 2 FC is, the greater the differential expression of down-regulated protein is. The closer the log 2 FC is to 0, the smaller the differential expression fold is. The right is KEGG pathway and the score of z score. When z score > 0, there are more up-regulated proteins than down-regulated proteins involved in this pathway, and this pathway is more likely to be activated. On the contrary, when z score < 0, the up-regulated proteins involved in this pathway are less than the down-regulated proteins, and this pathway is more likely to be inhibited. (The same analysis is applied to GO term).

Using g:Profiler, we were able to determine multiple pathways from KEGG analysis that are significantly different in TAC group in comparison to sham group (Adj p-value <0.05) (**Figure 7.b**). For example, pathways related to diseases such as dilated, hypertrophic or diabetic cardiomyopathies were all upregulated and, very interestingly, the related chord diagram shows that dilated and hypertrophic cardiomyopathies share most of proteins while diabetic cardiomyopathy seems to have a different pattern of upregulated proteins (**Figure 7.c**).

We also highlighted multiple pathway that could explain the defect in contractile function of the heart in our mice model. Indeed, cardiac muscle contraction, regulation of actin cytoskeleton and diverse cell junction pathways are impacted in pressure overload-induced cardiac hypertrophy (**Figure 7.d**).

Protein network clustering using STRING (**Supplementary Figure 9**), reveal numerous sarcomeric proteins, including myosin light chains (MYL2/3), myomesins (MYOM 1/2), tropomyosins (TPM1/3/4), desmin (DES) and all three troponins (TNNC1, TNNT2 and TNNI3). To note, previous work from the laboratory already confirmed TNNT2 (TnT) O-GlcNAcylation in an AngII-induced model of cardiac hypertrophy (Gelinas et al. 2018). The mitochondrial creatine kinase (CKMT2), intrinsically related to the transport of ATP to the myofibrils, was also identified as potentially hyper-O-GlcNAcylated in response to TAC. Concerning the structural regulation of cell structure and organisation, several proteins related to actin (ATCA1/2, ACTR3, ARPC) and microtubule dynamics (TUBA/B, DST, DYN), membrane trafficking (DNM2, RAB1), cellular junctions (VCL, CDH2) and finally nuclear transport (NUP93, KPNB1) were also enriched following TAC. In particular, we observed a 2.83-fold increase in the ratio of O-GlcNAc-enriched to total β-catenin (encoded by *Ctnnb1*) following TAC (**Supplementary Figure 10**).

More related to the development of cardiac hypertrophy and HF, we identified the Ser/Thr protein kinase (GSK3β), ERK2 (MAPK1) and upstream kinase MEK1/2 (MAP2K1, MAP2K2); RE-associated proteins involved in calcium-handling such as Serca2A (ATP2A2) and RyR2, the master kinase CaMKIIδ (CaMKIID) and PKA (PRKACA, PRKAR1A); and finally, several transcription factors such as Mef2 (MEF2D) and Smyd1.

### Changes in CaMKIIδ O-GlcNAcylation correlate with the improvement of cardiac function following AMPK activation

Our first hypothesis concerning the improvement of cardiac function mediated by metformin is an alteration of the intrinsic contractility of the cardiomyocyte. Therefore, we looked for proteins implicated in the regulation of sarcomeric contractility and calcium handling. Among them, CaMKIIδ came out as a highly interesting target, linked to adverse cardiac remodelling in different models of pathological cardiac hypertrophy and diabetic cardiomyopathies^40^. In our hands, we validated the O-GlcNAcylation state of CaMKIIδ in our model of TAC (**Figure 8).**

**Figure 8:**
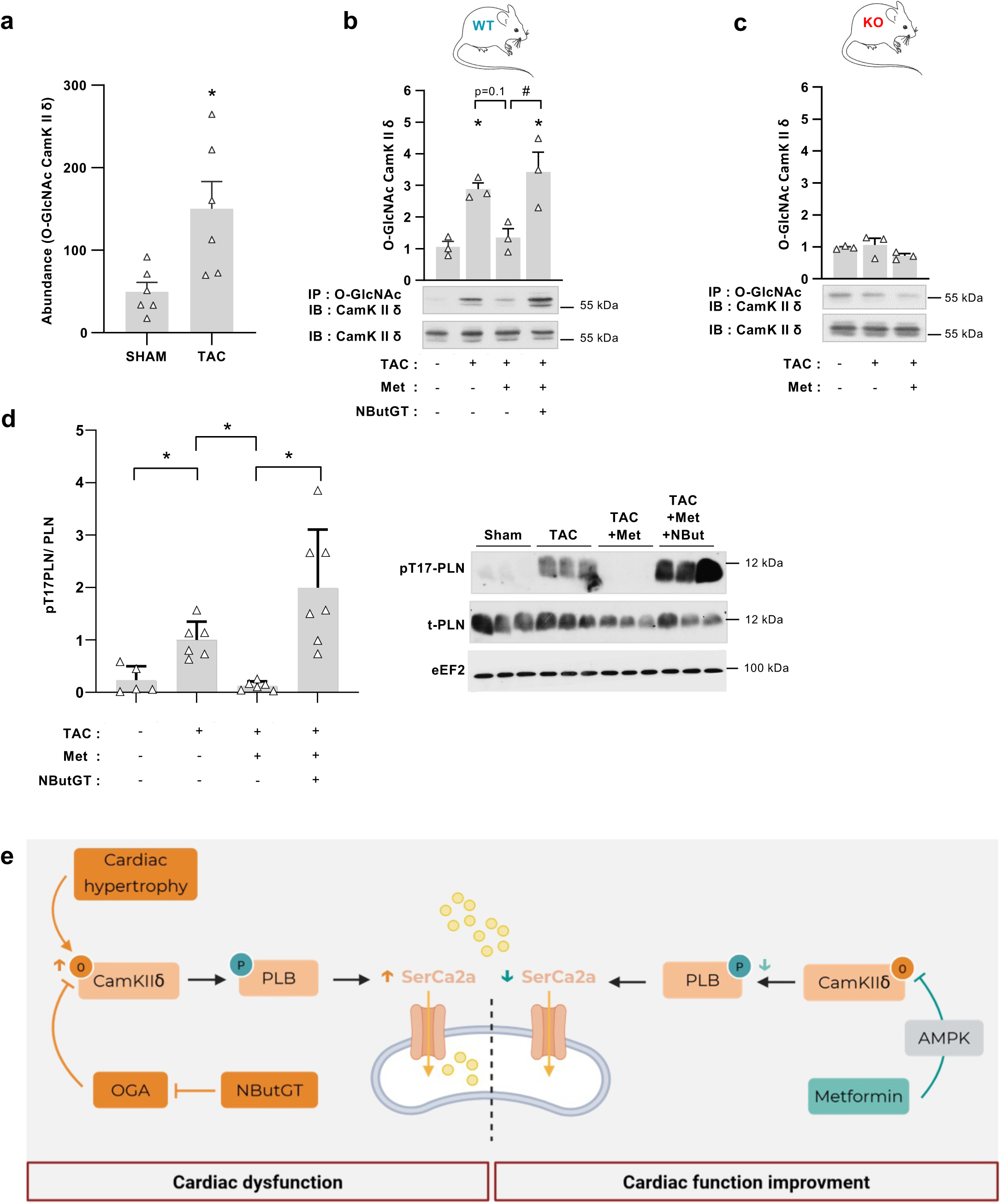
**CaMKII**δ **is O-GlcNAcylated in the hypertrophied heart.** 3 weeks after TAC surgery, WT mice (panel a) and AMPK α2 KO (panel b) were treated with or without metformin (met, 200 mg/kg/ d) in the presence or absence of NButGT (50 mg/kg/d) for 3 additional weeks. **a** Abundance of O-GlcNAcylated form of CaMKIIδ in response to TAC (vs. SHAM), detected by mass spectrometry. N=6. **b,c** Representative immunoblot and quantification of CaMKIIδ before (lower panel) and after (upper panel) immunoprecipitation with anti-O-GlcNAc antibody in WT mice (**b**) and AMPK α2 KO mice (**c**). **d** Representative immunoblot and quantification of of total phospholamban (t-PLN) and its Thr17-phosphorylated form (pT17-PLN) in Sham and TAC mice with or without metformin and/or NButGT treatment. N=3. **e** Schematic representation of the role of CaMKIIδ and its O-GlcNAcylation during cardiac hypertrophy. Hypertrophy increases O-glcNAcylation of CaMKIIδ, thereby promoting PLN phosphorylation, which disrupts SERCA2a-dependent calcium homeostasis and contributes to cardiac dysfunction; Conversely, metformin, through its action on AMPK activation, reduces O-glcNAcylation of CaMKIIδ, normalises PLN phosphorylation and SERCA2a function, and improves cardiac function, an effect that is reversed by NButGT treatment. Data are mean ± s.e.m and were analyzed using one-way ANOVA followed by Bonferroni post-test in *p<0,05 vs. corresponding SHAM mice, #p<0,05 vs. corresponding condition.

As shown in **Figure 8.a**, a substantial increase in CaMKIIδ O-GlcNAcylation occurs in the hypertrophied heart. Remarkably, this increase in O-GlcNAcylation is reduced with metformin treatment in WT mice (**Figure 8.b**), this effect being absent in AMPK α2 KO mice (**Figure 8.c**). As expected, this reduction in CaMKIIδ O-GlcNAc state is prevented when O-GlcNAc levels are maintained with NButGT treatment (**Figure 8.b**), perfectly reflecting the changes in cardiac function observed in WT mice.

Given previous evidence that O-GlcNAcylation increases CaMKIIδ activation^41^, we investigated whether CaMKIIδ O-GlcNAcylation resulted in increased phosphorylation of the CaMKIIδ substrate Phospholamban (PLN).

In the TAC model, we observed an increased PLN phosphorylation. Consistent with the changes in CaMKIIδ O-GlcNAcylation, metformin treatment completely abrogated this signal, whereas co-treatment with NButGT augmented PLN phosphorylation compared to metformin alone (Figure 8.d). Taken together, these findings support a model in which metformin-induced AMPK activation, reduces CaMKIIδ O-GlcNAcylation and, in turn, CaMKIIδ-dependent phosphorylation of PLN in pressure-overloaded hearts. This effect is prevented when O-GlcNAc levels are maintained with NButGT, indicating elevated O-GlcNAc–dependent CaMKIIδ activation to impaired cardiac function under pressure overload.

## 3. DISCUSSION

Past researches on AMPK activators provided strong evidences for the prevention of cardiac hypertrophy and attenuation of pathological cardiac remodelling^28–32^. However, there is currently no clear evidence that such activators can also reverse established cardiac hypertrophy and normalize heart functions. In this study, we demonstrated that AMPK activation *in vitro* using 911, effectively reverses cardiomyocyte hypertrophy. More importantly, our data provides new evidences that AMPK activator metformin decreases O-GlcNAc levels and significantly improves cardiac function in TAC-induced hypertrophic mice model. Interestingly, our proteomic workflow identify many O-GlcNAc-modified proteins related to metabolism, myocardial contractility and calcium-handling (*eg*. CaMKIIδ) which could mediate the beneficial action of metformin in the heart. These important findings indicate that attenuating excessive cardiac O-GlcNAcylation of specific proteins could be a successful therapeutic strategy in the treatment of heart failure.

The concept that AMPK is a negative regulator of cardiac hypertrophy has been largely demonstrated in the literature. In our previous work, we highlighted a discrepancy between the prevention of cardiomyocyte hypertrophy and the inhibition of AMPK targets, including p70S6K, NFAT, and ERK, raising O-GlcNAcylation as a predominant pathway mediating the anti-hypertrophic action of AMPK in the heart^38^. Here, we reported similar results using the recent and more potent AMPK activator 991, providing good evidence that 991-mediated AMPK activation can effectively prevents NRVM hypertrophy, but more importantly reverses its progression by lowering global protein O-GlcNAcylation. Importantly, counteracting this AMPK-mediated inhibition of O-GlcNAcylation with OGA inhibitors (PUGNAC or Thiamet G) totally blunts the anti-hypertrophic action of the kinase *in vitro,* reinforcing the idea that O-GlcNAcylation is a critical actor in the anti-hypertrophic action of AMPK. It is tempting to hypothesize that such increase in O-GlcNAcylation is sufficient to promote cardiomyocytes hypertrophy by itself. Indeed, myocardial OGT overexpression in mice lead to severe dilated cardiomyopathy and premature death^18,19,21^. However, O-GlcNAc inducers (e.g. GlcN, PUGNAc and NButGT) incubated alone were not able to promote hypertrophic growth in absence of pro-hypertrophic agents, at least at the concentration used.

The molecular mechanisms explaining how AMPK regulates HBP and O-GlcNAcylation in the heart are still challenging but growing evidence indicates that GFAT can be substrate for AMPK^26^. We and others, reported that AMPK activation induces GFAT1 phosphorylation at Ser243, promoting a reduction in GFAT activity and subsequent reduction of O-GlcNAc levels in different cellular models^38,42,43^. GFAT being the rate liming step of HBP, we postulate that its inhibition could be sufficient to block NRVM hypertrophy and explain the attenuation of O-GlcNAcylation induced by AMPK activation. Interestingly, inhibition of GFAT by DON (a pharmacological inhibitor competing with glutamine on the active site of GFAT) effectively inhibit protein O-GlcNAcylation and cardiac hypertrophy PE-induced hypertrophic markers to progress in NRVMs^14^. A more recent study indicates that DON preferentially exerts its anti-hypertrophic action by inhibiting GFAT2 *in vivo*^20^. Here, we show that DON can actually reverse NRVM hypertrophy through the decrease of O-GlcNAcylation.

Our *in vitro* model of NRVM however exhibits several limitations and raises the necessity to evaluate AMPK-dependent O-GlcNAc signalling in a more complex model of cardiac hypertrophy. Different studies have already reported increased AMPK activation in the heart following metformin treatment, even though it also displays AMPK-independent effects^35,39^. In human, metformin is known to improve cardiovascular outcomes. In HFrEF patients, three months-treatment with metformin is able to increase myocardial efficiency by 20% notably by reducing myocardial oxygen consumption^44^. A systematic review from nine randomized controlled trials, reported beneficial effects of metformin-monotherapy in controlling heart failure–related outcomes in patients with or without diabetes^45^. They provide evidence of lower LDL levels, insulin resistance, blood pressure but also NT-proBNP levels (a marker of the failing heart). They also demonstrated improvement in myocardial glucose uptake and fatty acid oxidation. Another meta-analysis of forty studies showed a reduced all-cause mortality and incidence of CV events in comparison to non-medicated patients^46^.

Improvement of both systolic and diastolic function have been reported in different animal models^47^. In line with these previous studies, we demonstrated that metformin treatment has a profound beneficial impact on LV function, even being able to normalize systolic function in mice. Despite many AMPK targets already proposed in the literature as responsible for the beneficial action of metformin, we however reported that the decrease in O-GlcNAcylation is one crucial actor in this process.

Our data revealed that metformin reduces O-GlcNAc levels and improves cardiac functions in WT but not in AMPKα2 KO mice, demonstrating that the beneficial effect of metformin is mediated by AMPK. AMPKα2 is the predominant catalytic isoform in cardiomyocytes, while α1 is highly expressed in non-myocyte cardiac cells including fibroblasts and endothelial cells, suggesting that AMPK primarily acts within the cardiomyocyte to mediate these effects^48,49^. However, because we revealed a discrepancy between the reversibility of cardiomyocyte hypertrophy *in vitro* (simplified monoculture of NRVM) and the lack of anti-hypertrophic action *in vivo* (reflecting complex cell-to-cell and systemic communications), we cannot exclude the contribution of other cardiac cell types to the AMPK-mediated regulation of O-GlcNAcylation and cardiac remodelling. Indeed, sustained O-GlcNAcylation has also a well-recognized detrimental effect on vasculature through the O-GlcNAcylation of the endothelial nitric oxide synthase (eNOS)^50,51^. Interestingly, eNOS inhibition correlates to an increase O-GlcNAcylation and reciprocal reduction of phosphorylation at Ser1177, a well-known activating site targeted by AMPK in the endothelium^52^. One other example is the transcription factor Sp1. In cardiomyocytes, Sp1 is a key regulators of genes implicated in cardiac hypertrophy including β-MHC^53^. Interestingly, the expression levels of β-MHC correlates to the modulation of the EF and FS, which lead us to postulated that the modulation of β-MHC expression could be dependent on O-GlcNAcylation of transcription factor such as Sp1^54^. We indeed reported a significant increase in both Sp1 protein levels and O-GlcNAcylation in our TAC model.

In the present study, we showed that AMPK activation, and subsequent reduction of O-GlcNAc levels, improves cardiac functions but do not affect established cardiac hypertrophy, while our previous work reported that blockade of O-GlcNAcylation by AMPK activation prevented early cardiac hypertrophy^38^. We interpret these findings to indicate that O-GlcNAcylation seems to be a necessary trigger for the initial development of pressure overload-induced cardiac hypertrophy but that, at later stages of the disease, sustained elevation of O-GlcNAcylation negatively impacts LV function, favouring the transition of pathological hypertrophy to HF. A comparable hypothesis has been formulated by Zhu and colleagues that surprisingly reported that a strong reduction of protein O-GlcNAcylation via OGT knock-out does not reduce cardiomyocyte size during either early or established hypertrophy but slightly exacerbate it^18^. In our model, OGT is not affected and O-GlcNAcylation is mildly reduced using OGA inhibitor NButGT, supporting the idea that a fine-tuning of O-GlcNAcylation is crucial for cell survival^55^. Moreover, most of the beneficial effects described in the literature are associated with a short exposure and relatively moderate increase or decrease in protein cardiac O-GlcNAcylation^56^. This is especially important as cardiac O-GlcNAcylation and regulatory enzymes undergo temporal changes following pressure-overload, with more pronounced increase in O-GlcNAc levels in the first weeks following pressure-overload^17^.

Changes in protein O-GlcNAcylation and consequences on hypertrophic growth and cardiac function may be due to differential O-GlcNAc-modified proteins and additional factors regulating heart function. This is why a better understanding of the repertoire of protein modified during the progression of the disease is valuable. Cardiac dysfunctions such as seen in diabetic cardiomyopathies are related to the O-GlcNAcylation of several calcium-handling (e.g. SERCA2a and PLN), contractile proteins (e.g. troponin I/T) or transcription factors (Sp1). Remarkably, numerous were found to be increased in response to TAC in our O-GlcNAcylomic data. Among them, CaMKIIδ has emerged as a highly interesting target since dysregulated kinase activity has been linked to maladaptive cardiac remodelling^41^. In the heart, CaMKII is O-GlcNAcylated at Ser280 under hyperglycemic conditions, leading to its autonomous activation^57^. This resulted in the aggravation of spontaneous SR calcium leak and markedly increased ROS production in cardiomyocytes, both effects being prevented by CaMKII invalidation^58,59^. With the same idea, CaMKII inhibitor or O-GlcNAc inhibitor DON, significantly counteract the reduction of contractile properties induced by the elevation of glucose in non-diabetic rat cardiac muscle^60^. In our hands, we confirmed the specific O-GlcNAcylation of CaMKIIδ and showed a marked increase in TAC-induced hypertrophic mice, correlating with the overall decline in systolic function. Interestingly, CaMKIIδ O-GlcNAcylation was significantly reduced upon metformin treatment in WT mice, suggesting a potential role for the kinase in the improvement of cardiac function mediated by AMPK activation. Together with the accompanying changes in PLN phosphorylation, these findings support a model in which O-GlcNAc–dependent CaMKIIδ activation contributes to contractile dysfunction under pressure overload and is mitigated by AMPK activation. These results are in adequacy with the work of Ling et al. which revealed that, even though TAC-induced early cardiac hypertrophy remained intact in CaMKIIδ KO mice, the transition to HF was significantly attenuated, suggesting that CaMKIIδ plays a fundamental role in maladaptive cardiac remodelling^61^. Assessment of cardiomyocyte contractility and ROS production would potentially provide more arguments to support this hypothesis.

Among the other targets playing a role in the intrinsic contractility of the cardiomyocyte, Ramirez-Correa and colleagues identified several O-GlcNAcylated sites distributed on multiple sarcomeric proteins including α-sarcomeric actin, MHC, MLC, TnI and tropomyosin (Tpm)^62^. The same research group showed that excessive O-GlcNAcylation is sufficient to cause myofilament dysfunction by decreasing Ca^2+^ sensitivity in the diabetic myocardium^62^. Interestingly, specific removal of O-GlcNAcylation by OGA restores myofilament response to Ca^2+.^ Here, we reported the specific O-GlcNAcylation of sarcomeric proteins Troponin I and T, the latter being already reported as regulated by metformin in AngII-induced hypertrophic mice^38^.

A recent study from Ducheix *et al.* reported increased cardiac β-catenin O-GlcNAcylation in mouse models of diabetic cardiomyopathy and showed that selectively increasing this modification induced hypertrophy in cultured cardiomyocytes^63^. The higher ratio of O-GlcNAc-enriched to total β-catenin early after TAC raises the possibility that this modification also contributes to pressure overload-induced hypertrophy.

In summary, our study highly suggests that AMPK activation in the heart improves systolic function mainly by regulating HBP and O-GlcNAcylation. This work provides new evidences that reversing excessive cardiac O-GlcNAcylation could be a successful therapeutic strategy in the treatment of heart failure. Additional studies are however required to identify the consequences of specific O-GlcNAcylation of proteins such as CaMKIIδ in the progression of the disease.

## 4. METHODS

### 1. Animal care

Animal handling and experimental procedures of this study were approved by the local Animal Research Committee of the UCLouvain (Comité d’éthique facultaire pour l’expérimentation animale, 2016/UCL/MD/027 and 2021/UCL/MD/016) and conformed to the American Heart Association Guidelines for Use of Animal in Research. Animals were housed with a 12 h/ 12 h light/dark cycle, with the dark cycle occurring from 6.00 p.m. to 6.00 a.m. Mice were observed daily with free access to water and standard chow (or other if specified).

### 2. Reagents and chemicals

PE, metformin, PUGNAc, DON, AICAr and phenformin were from Sigma. Wheat germ agglutinin (WGA)/rhodamine was from Vector Biolab. A769662 was from R&D Systems. 991 compound was kindly provided by Benoit Viollet (Institut Cochin, DR2 Inserm, Paris, France) and NButGT by Benjamin Lauzier (Institut du thorax, CNRS, INSERM, Nantes Université, Nantes, France). The list of antibodies used in present in Supplemental Table 4.

### 3. NRVM culture and treatments

NRVM were isolated (as previously described) from 1- to 3-days old Wistar rat pups. After sacrifice under aseptic conditions, hearts were harvested and cut into pieces in Hank’s balanced salt solution (HBSS). They were then transferred in 30 ml HBSS solution containing 1 g/L trypsin and incubated for 4 h at 4 °C under constant agitation. A second digestion was performed using 0.5 g/L collagenase solution in Iscove’s modified dulbecco’s medium (IMDM). Digested hearts solution was then centrifuged (1220 g, 10 min, 4 °C), and pellets were resuspended in 10 mL IMDM. Cardiomyocytes were isolated on a 39% Percoll isotonic solution following centrifugation (3660 g, 30 min, 15 °C) and resuspended in IMDM containing 2% penicillin-streptomycin (PS) and 10% foetal bovine serum (FBS). After plating, cardiomyocytes were maintained for 2 days in IMDM with 10% FBS and 2% PS at 37 °C and 5% CO2. NVRM were incubated in serum-free IMDM for 2 h before stimulation with the pro-hypertrophic agent (PE, 20 μM) for 24 h. Either at the same time or after 24 h, different AMPK activators such as 991 (1 μM), A769662 (12,5 μM), phenformin (0,03 mM) or AICAr (5 mM) were used to activate AMPK. OGA inhibitor PUGNAc (50 μM) or ThiametG (30 nM) were used to increase O-GlcNAc levels and study O-GlcNAc signalling. See Figure legends for more details about specific NRVMs treatments. At the end of incubation time, NRVM were lysed in a buffer containing 50 mM HEPES (pH 7.5), 50mM KF, 1mM KPi, 5mM EDTA, 5mM EGTA, 1 mM DTT, a standard protease inhibitor mixture (Sigma), Triton 1% (vol/vol) and O-GlcNAc inhibitors (Alloxan/PUGNAc 1 mM). Lysates were centrifuged (10000 g, 15 min, 4 °C) and supernatants were stored at −80 °C.

### 4. AMPK knockdown by siRNA transfection

NRVMs were transfected at the same time as being platted with either control non-targeting siRNA (ON-TARGETplus Non-targeting siRNA, D-001810-01 from GE Healthcare, 50 nM) or pooled siRNA targeting both AMPKα1 and AMPKα2 (AMPKα1/ α2 siRNA) (ON-TARGETplus Smart pool siRNAs, L-100623, and L-091373 from GE Healthcare, 50 nM) using lipofectamine RNAimax transfect reagent (Invitrogen) according to the manufacturer’s protocol. After 66 h of transfection, the medium was replaced, and cells were treated as described in Figure legends.

### 5. Evaluation of cardiomyocyte hypertrophy

α-actinin immunofluorescence staining was performed to evaluate NRVM size. Before treatments, NRVMs were plated on coverslips at a confluence of 40%. At the end of treatments, NRVMs were fixed in 4% paraformaldehyde and permeabilised with 0.2% Triton X-100 for 30 min on ice. Cardiomyocytes were then blocked with 0.1% bovine serum albumin (BSA) and incubated 1 h with the anti-α actinin primary antibody at room temperature, followed by 1 h with an anti-mouse secondary antibody coupled to Alexa fluor 594. Cells were visualised with an Axioskop 40 microscope and images were captured at ×20 magnification. Cell size (>100 cells per sample) was determined using AxioVision software.

### 6. Preparation and treatment of ARVMs in primary culture

ARVM were isolated from young male Wistar rats. Hearts were perfused using a Langendorff system with a Krebs-Henseleit buffer containing 5 mM glucose, 2 mM pyruvate, and 10 mM HEPES (pH 7.4) but no Ca2+. The perfusate was then supplemented with 0.2 mM Ca2+, 1 mg/ml collagenase (Worthington), and 0.4% (wt/ vol) BSA for 30 min, before removing the heart from the perfusion system. After mechanical homogenisation of the heart, Ca2+ was progressively reintroduced to reach a final concentration of 1 mM. The pellet containing ARVMs was then filtered and resuspended in MEM medium (Sigma) containing 1.2 mM Ca2+, 1% PS, 2.5% FBS and 20 mM HEPES pH 7.6. ARVM were plated in coated wells with laminin (Sigma) and stored in a 95% O2, 5% CO2 incubator at 37 °C for 2 h. 24 h after being placed in a serum-free medium, ARVM were treated 48 h with PE (100 μM) to induce hypertrophy. At the end of incubation time, ARVM were treated with 991 (1 μM) and/or PUGNAc for an additional 24 h. Cell lysis and surface areas measurement were realized as previously described for NRVM.

### 7. TAC-induced hypertrophy and treatments

#### TAC surgery

Mice were anesthetized with an intraperitoneal injection of a solution of ketamine (150 mg/kg) and xylazine (10 mg/kg). Under a microscope, a constrictive band was placed and tightened around the aorta with a 27-G blunted needle. In sham-operated mice, the ligature was not tightened. The chest was closed with a polypropylene suture and animals were treated with 0.1 mg/kg of buprenorphine after surgery. Doppler measurements of trans-stenotic gradients were performed one-week post-surgery, and only TAC mice with a velocity higher than 2.5 m/s were kept in experiment.

#### Exploratory cohort

A first cohort of mice was used to determine O-GlcNAcylation level evolution over cardiac hypertrophy development. In this purpose, WT mice underwent trans-aortic constriction surgery (TAC) for 10 (D10) or 42 days (D42) to induce hypertrophic development. At D0, D10 and D42 cardiac parameters were followed by echocardiography and animals were sacrificed at D10 or D42 to determine O-GlcNAcylation level in the heart. TAC mice were compared to sham-operated group.

#### Main cohort

Twelve to sixteen-week-old male and female C57BL/6N AMPKα2 deficient mice (AMPKα2 KO) and their control littermates (AMPKα2 WT) underwent TAC surgery to induce cardiac hypertrophy and were compared to sham-operated group as control. Three weeks after the induction of cardiac hypertrophy upon TAC surgery, WT and AMPKα2 KO mice were treated daily with metformin (200 mg/kg/d) in drinking water for 3 additional weeks to activate AMPK. Part of the cohort was also treated for 3 weeks with NButGT (50 mg/kg/d) by intraperitoneal injection (once every 48 h). NButGT was dissolved in saline buffer (NaCl 0.9%) at a concentration of 10 μg/μL and ∼150 μL was injected in mice. According to the increase in O-GlcNAc levels seen after 6 h of treatment, the last injection was done 6 h before sacrifice in the morning. After 6 weeks of experiments and animal euthanasia, hearts were washed in PBS and in a solution of KCl (250 mM) to maintain diastole. The apex was then freeze-clamped in liquid nitrogen and stored at −80 °C, while the upper side of the heart was fixed in 4% paraformaldehyde and embedded in paraffin for further analyses. For immunoblotting experiments, 20 mg of heart was homogenised in 200 μl of RIPA lysis buffer (Thermo Scientific) supplemented with protease/phosphatase inhibitor cocktail (Sigma) and O-GlcNAc inhibitors (1 μM Alloxan/PUGNAc).

### 8. Echocardiographic measurements

Transthoracic echocardiography was performed with a Vevo 2100 Imaging system (FUJIFILM VisualSonics, Toronto, Canada) equipped with a 30 MHz transducer. Mice were anaesthetized by isoflurane inhalation at concentrations between 4 and 4.5% (induction) and between 1.5 and 2% (maintenance) in 100% oxygen. Echocardiography was performed at baseline (1–3 days pre-op), 1, 3, and 6 weeks post-TAC. Cardiac parameters were measured in 2-dimensional (2D) B-mode long axis and M-mode. LV volumes were measured using B-mode parasternal long-axis images at end-systole and end-diastole, from which ejection fraction (EF %) was deduced. LV mass was assessed from long axis measurements and normalised by the tibia length measured at sacrifice. Fractional shortening (FS %) and LV internal dimensions such as the anterior and posterior wall thickness were measured at end-diastole and systole from M-mode recordings. LV mass was calculated using the following equation: LV mass = 1.05[(IVS + LVID + LVPW)^3^-(LVID)^3^] where IVS is the interventricular septal thickness, LVID, the LV internal diameter and LVPW, the LV posterior wall thickness. Measurements were performed by the same operator, blinded to the experimental groups.

### 9. Cardiomyocyte cross sectional area measurement

Hearts were fixed in 4% paraformaldehyde and embedded in paraffin to generate heart sections of 5 μm. After deparaffinisation and dehydration, heart sections were incubated 2 h with WGA/rhodamine (1/150) at room temperature before washing with PBS and mounting (vectashield H-1000, Vector Laboratories). Pictures were acquired with a Zeiss AxioImager microscope with a 40× objective. Cell size (>100 cells / sample) was determined using Axiovision.

### 10. Fibrosis measurement

Picrosirius red staining was used to quantify myocardial fibrosis in heart sections. Heart sections were treated with 1% phosphomolybdic acid for 2 min, washed with H2O and incubated in 0.1% picrosirius red solution for 2 h at room temperature. Sections were then quickly rinsed in hydrochloric acid 0.01 M, washed with H2O, and mounted with Entellan. Stainings were digitised using the Leica SCN400 slide scanner (Leica Microsystems). Fibrosis was quantified as picrosirius red positive area relative to the total area of interest.

### 11. Immunoblot and immunoprecipitation analysis

Lysate supernatants (20 μg of total protein extract) were loaded on SDS-PAGE gel and transferred onto polyvinylidenedifluoride (PVDF) membrane. After blocking in BSA 5% TBS-Tween 20 0.1%, membranes were probed with the appropriate antibodies to assess phosphorylation or total protein level. The appropriate secondary antibody conjugated to HRP and the BM chemiluminescence blotting system (Roche) were used for detection. Antibodies used for these experiments are listed in supplemental table 4. Band intensities were quantified by scanning and processing with program Image J were normalized relative to a loading control (anti-eEF2 or anti-GAPDH, performed on the same gel). When present, vertical lines denote that samples were run on the same gel but are not contiguous. The uncropped version of all the blots can be found in Supplementary Figure S13-S14.

For the immunoblotting of O-GlcNAc proteins after O-GlcNAc immunoprecipitation, 500 µg of total heart homogenate were immunoprecipitated with anti-O-GlcNAc RL2 antibody (1 μg, Abcam) overnight at 4°C following pre-clearing of the lysate with pre-washed protein G Sepharose beads. After three washing with TBS (50 mM Tris-Cl, 150 mM NaCl at pH 7.6), immunoprecipitated O-GlcNAc proteins were eluted with Laemmli buffer and boiled 10 min at 100°C. Protein separation was performed by SDS-PAGE and immunoblotting was realized with specific antibodies.

### 12. Gene expression analysis

Total RNA was isolated from NRVM or mouse heart with RNeasy mini-kit and treated with DNase according to the manufacturer’s standard protocol (Qiagen). RNA was quantified using NanoDrop (Thermo Fisher Scientific), and reverse transcription was performed for 1 h at 37 °C with 1 μg of total RNA in the presence of oligo(dT) primers (primer poly(dT) (Roche) and Moloney-Murine Leukemia Virus Reverse Transcriptase (Invitrogen). Real-time quantitative PCR (RT-qPCR) was performed on IQ5 (Bio-Rad) using the QPCR Core kit for Sybergreen (Eurogentec). RPL32 was used as housekeeping gene for mRNA measurement. Primers used for these experiments are listed in Supplemental table 3.

### 13. Mass spectrometry

With the goal to identify O-GlcNAcylated proteins that could be involved in the development of maladaptive cardiac remodelling we used a technology allowing us to identify potentially O-GlcNAcylated proteins from heart tissues by mass spectrometry or O-GlcNAcylomic. This technique is composed of three different steps (**Supplementary Figure S10**).

Prior, 20 mg of freeze-clamped hearts were homogenized in 200 μL of RIPA lysis buffer (25 mM Tris HCl, 150 mM NaCl, 1% NP-40, 1% sodium deoxycholate, 0.1% SDS at pH 7.6) supplemented with a protease/phosphatase inhibitor cocktail (ThermoFisher) and 1 μM of O-GlcNAc cycling enzyme inhibitors (Sigma-Aldrich). 500 μg of proteins from the lysate resuspended in 200 μL were then precipitated using chloroform/methanol (MeOH) precipitation method. Briefly, 600 μL of MeOH, followed by 150 μL of chloroform and 400 μL of 18 megaOhm water were added to the sample. After centrifugation of 5 min at 13,000×g, the upper aqueous phase was carefully removed and discarded. Additional 450 μL MeOH were added to pellet the protein after centrifugation for 5 min at 13,000×g. The supernatant was then removed, and the pellet air dried for 5 min. Finally, proteins were resuspended in 40 μL of 1% SDS in 20 mM HEPES pH 7.9 and heated 5-10 min at 90°C.

*Enzymatic labelling and purification of O-GlcNAcylated proteins* – O-GlcNAc moiety from proteins were labelled with tetramethylrhodamine azide (TAMRA) using the Click-iT® O-GlcNAc enzymatic labelling system kit (C33368) followed by the Click-iT® protein analysis detection kit (C33370) from Invitrogen according to the manufacturer’s instructions. NEFTD buffer (100 mM NaCl, 50 mMTris-HCl, 5 mM EDTA, 6% NP-40 at pH 7.4) was then used to quench the SDS. Lysate was precleared with protein G sepharose beads to avoid non-specific binding of proteins prior to immunoprecipitation of TAMRA labelled proteins. Supernatant was then incubated with pre-washed protein G sepharose beads (10 µL) coupled with anti-TAMRA antibody (10 µg, A6397, Invitrogen) for 1.5 h at 4°C. The beads were washed once with NEFTD buffer (100 mM NaCl, 50 mM Tris-HCl pH 7.4, 5 mM EDTA, 6% NP-40) and three times with NEFT buffer (NEFTD without NP-40) and finally boiled 5 min in Laemmli buffer (2 mM EDTA, 4% SDS, 20% Glycerol, 0.004% bromophenol blue, 50 mM DTT and 100 mM Tris at pH 6.8) to elute O-GlcNAc proteins. Proteins were then separated on 1 mm on SDS-PAGE gel and stained with Coomassie blue (Sigma-Aldrich).

*In-Gel Digestion and identification of O-GlcNAcylated Proteins* – SDS-PAGE gels were cut in five bands of equal size and digested within the gel using trypsin. Peptides separation was performed using a C18 reversed-phase analytical column (Thermo Scientific) on an Ultimate 3000-nLC RSLC system. Peptides were subjected to Nano-Spray-Ionization source followed by tandem MS/MS in a tribrid Fusion Lumos Orbitap analyser coupled online to nano-LC. Spectra were acquired by a data dependent scan routine with ion precursor detection in the Orbitrap and daughter ions in the Iontrap. The resulting MS/MS data were processed using Sequest HT search engine within Proteome Discoverer 2.4 against a rat protein database obtained from Uniprot (29 953 entries). Trypsin was specified as cleavage enzyme allowing up to 2 missed cleavages, 4 modifications per peptide and up to 5 charges. Mass error was set to 10 ppm for precursor ions and 0.1 Da for fragment ions. Oxidation on methionine, carbamidomethyl on cysteine were considered as variable modifications. False discovery rate (FDR) was assessed using Percolator and thresholds for protein, peptide and modification site were specified at 1%. The filtered Sequest HT output files for each peptide were grouped according to the protein from which they were derived and abundance was evaluated by label-free quantification within Proteome Discoverer from area under the curve of MS1 intensities.

*LC-MS/MS analysis* – The analysis was conducted in R (R Core Team, 2020). Expression values were log2 transformed but not subjected to normalization given the data acquisition technique involve an enrichment of O-GlcNAc proteins through immunoprecipitation prior to MS analysis. To maximize stringency, only proteins reliably detected in all experimental replicates (n=6) were considered. The differential expression between SHAM and TAC groups was statistically assessed through linear models using empirical Bayes methods for variance modelling, as implemented in the R/Bioconductor limma package where the group effect was the only one included in the models. P-values were adjusted for multiple testing with the Benjamini-Hochberg FDR procedure. Proteins having a group effect with an adjusted p-value (q) q < 0.05 were arbitrary considered differentially expressed between control and treated group with either high or very high confidence score, respectively.

### 14. Pathway analysis and bioinformatics

To identify the pathway annotations of O-GlcNAcylome, the list of proteins displaying significantly increased O-GlcNAcylation was ranked according to q values and uploaded into the g:Profiler platform, and an ordered query was performed using the Mus musculus database. KEGG and/or WikiPathways (WP) annotating 250 proteins or less were considered in order to filter out large annotations that provide limited interpretative value. The g:SCS (shortest common superstring) algorithm was used for multiple hypothesis testing corrections using a default alpha threshold of 0.05. Cytoscape (version 3.8.0) stringApp plugin was used to import data from STRING. Clustering of the STRING network was performed with the Markov Cluster (MCL) algorithm. Auto-annotate plugin of Cytoscape was used to identify pathways/processes corresponding to these protein clusters based on Stringdb description and GO annotations.

### 15. Statistical analysis

The sample size was not pre-determined by statistical analyses and was chosen according to previous publications. The ‘*N*’ number represents the number of animals for *in vivo* experiments and the number of biological replicates for *in vitro* experiment. No particular inclusion/exclusion criteria were applied. No particular randomization method was applied in this study. Quantification of cardiomyocyte area and echocardiography data analyses were performed by blinded researchers, the others experiments were performed in a non-blinded manner. Results are expressed as mean ± s.e.m. unless otherwise stated. The statistical significance was calculated using (un)paired Student’s t-test or a One-way and Two-way analysis of variance using the Bonferroni post-hoc test. The significance threshold was set at p < 0.05.

## 4. FUNDINGS

This work was supported by grants from the Fundamental Research of excellence in Strategic areas – Walloon Excellence in Life Sciences and Biotechnology FRFS-WELBIO (Belgium), the Fonds National de la Recherche Scientifique FNRS (Belgium), Action de Recherche Concertée from Wallonia-Brussels Federation and thanks to the mobility partnership between France and the Wallonia-Brussels Federation of Belgium Hubert Curien Partnership Tournesol (PHC Tournesol). JD is FRIA (Fund for Research Training in Industry and Agriculture, Belgium) grantee. SH is senior research associate at the FNRS.

## 5. CONFLICTS OF INTEREST/COMPETING INTERESTS

The authors declare no competing interests.

## 6. AVAILABILITY OF DATA AND MATERIAL

Requests for access to other data should be addressed to senior author Luc Bertrand. All requests will need to specify how the data will be used and will require approval by co-investigators.

## 7. AUTHORS’ CONTRIBUTIONS

LBe had full access to all of the data in the study and take responsibility for the integrity of the data and the accuracy of the analyses; Concept and design: LBe, JD, LBu; Acquisition, analysis, or interpretation of data: JD, LBu, NF, LG, EV, CD, AM, EPD, HE, DV; Drafting of the manuscript: JD, NF, LBu, LB; Critical revision of the manuscript for important intellectual content: SH, CB, LB, DV; Statistical analysis:, JD, DV; Obtained funding: SH, CB, BL, LB. All the authors have read the manuscript and approved its submission. BV provided the AMPK alpha2 KO mice.

## Notes

### Competing Interest Statement

The authors have declared no competing interest.

