## Supplemental file for "Metformin-mediated AMPK activation improves cardiac function in the failing heart by inhibiting O-GlcNAcylation"

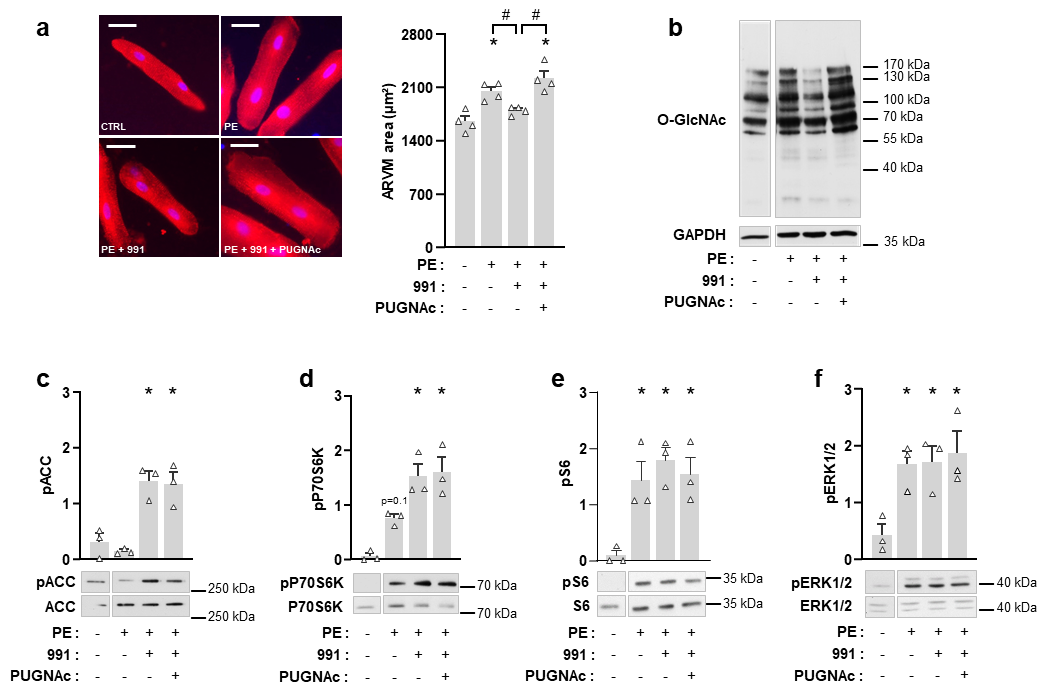

**Supplementary Figure S1: 991 compound prevents ARVM hypertrophy by inhibiting *O*-GlcNAcylation.** ARVM were treated with or without phenylephrine (PE, 100 μM) in the presence or absence of 991 (1 μM) and PUGNAc (50 μM) 48h. **a** Representative images and quantification of cardiomyocyte area evaluated after α-actinin immunostaining. Scale bar, 20 μm. *N*=4. **b** Representative immunoblot of *O*-GlcNAc levels. **c** Representative immunoblot and quantification of ACCSer79 phosphorylation. *N*=3. **d** Representative immunoblot and quantification of p70S6KThr389 phosphorylation. *N*=3. **e** Representative immunoblot and quantification of pS6S235/236 phosphorylation. *N*=3. **f** Representative immunoblot and quantification of ERKThr202/Tyr204 phosphorylation. *N*=3. Data in are mean ± s.e.m and were analysed using one-way ANOVA followed by Bonferroni post-test. *p<0,05 vs. corresponding untreated cells, #p<0,05 vs. corresponding condition.

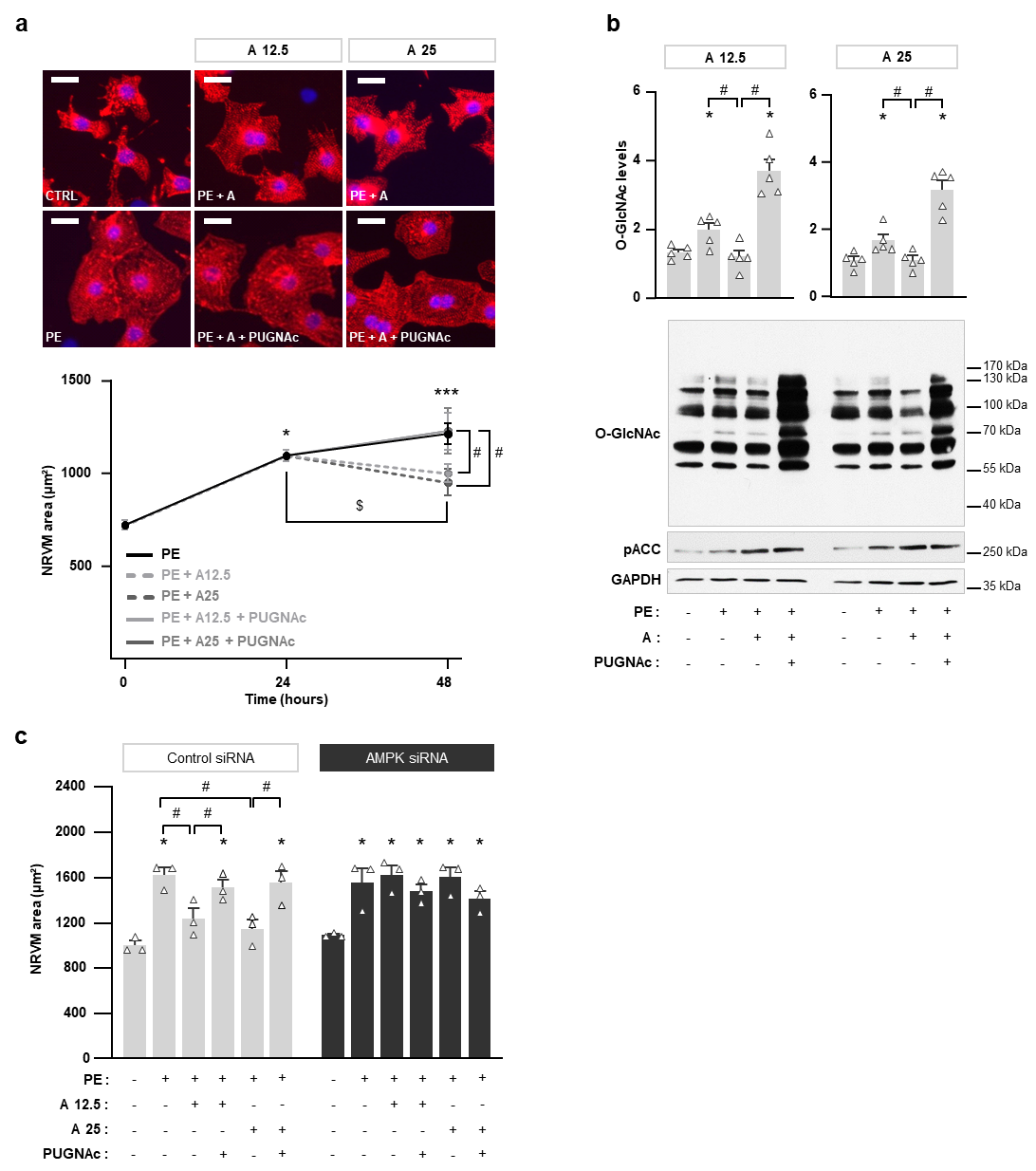

**Supplementary Figure S2: A769662 compound reverses NRVM hypertrophy.** NRVM were treated with or without phenylephrine (PE, 20 µM) for 24h prior AMPK activation with A769662 compound (12,5 µM or 25 µM) and PUGNAc (50 µM) for an additional 24h period. **a** Representative images and quantification of cardiomyocyte area evaluated after α-actinin immunostaining. Scale bar, 20 µm. *N*=3. **b** Representative immunoblot and quantification of protein O-GlcNAcylation levels *N*=5. **c** Quantification of cardiomyocyte area evaluated after α-actinin immunostaining in presence/absence of control non-targeting siRNA or AMPKα1/α2 siRNA (AMPK siRNA) for 48 h. *N*=3. Data in are mean ± s.e.m and were analysed using One-way ANOVA followed by Bonferroni post-test in (**b**) or Two-way ANOVA followed by Bonferroni post-test in (**a,c**). **p*<0,05 vs. corresponding untreated cells, ^#^*p*<0,05 vs. corresponding condition., ^$^*p*<0,05 vs. corresponding PE at 24h. GAPDH was used as loading control.

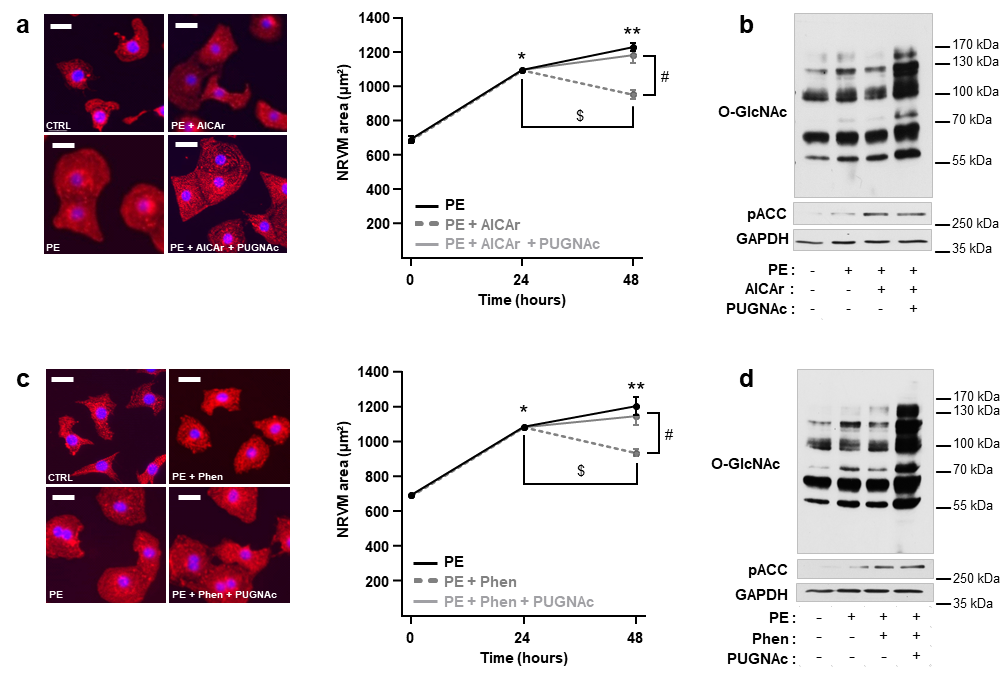

**Supplementary Figure S3: AICAr and Phenformin reverses NRVM hypertrophy**. NRVM were treated with or without phenylephrine (PE, 20 µM) for 24h prior AMPK activation with Phenformin (0,03 mM) or AICAr (0,25 mM) and PUGNAc (50 µM) for an additional 24h period. **a,c** Representative images and quantification of cardiomyocyte area evaluated after α-actinin immunostaining. Scale bar, 20 µm. *N*=3. **b,d** Representative immunoblot of protein O-GlcNAcylation levels. Data in are mean ± s.e.m and were analysed using Two-way ANOVA followed by Bonferroni post-test in (b,e). *p<0,05 vs. corresponding untreated cells, #p<0,05 vs. corresponding condition, $p<0,05 vs. corresponding PE at 24h. GAPDH was used as loading control.

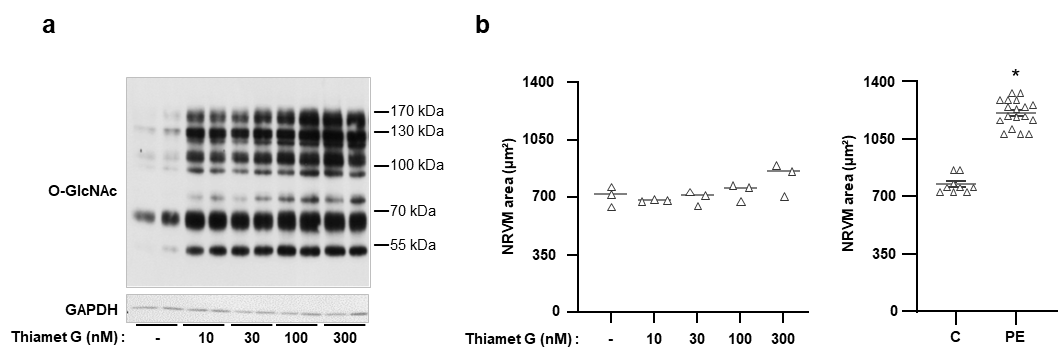

**Supplementary Figure S4: Thiamet G increases O-GlcNAcylation without promoting NRVM hypertrophy**. NRVM were treated with increasing concentration of Thiamet G for 24h. **a** Representative immunoblot of protein *O*-GlcNAcylation levels. **b**.Quantification of cardiomyocyte area evaluated after α-actinin immunostaining. *N*=3. Data in are mean ± s.e.m and were analysed using One-way ANOVA followed by Bonferroni post-test. GAPDH was used as loading control.

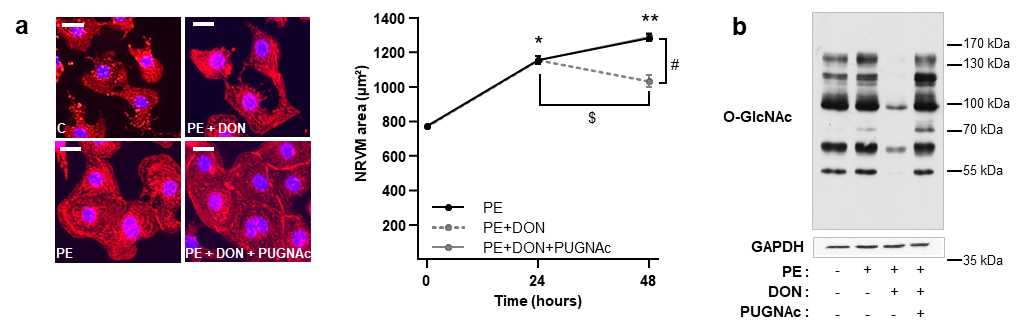

**Supplementary Figure S5: HBP inhibition with DON reverses NRVM hypertrophy**. NRVM were treated with or without phenylephrine (PE, 20 μM) for 24h prior to HBP inhibition with DON (20 μM) and PUGNAc (50 μM) for an additional 24h period. **a** Representative images and quantification of cardiomyocyte area evaluated after α-actinin immunostaining. Scale bar, 20 μm. *N*=3. **b** Representative immunoblot of protein *O*-GlcNAcylation levels. Data in are mean ± s.e.m and were analysed using two-way ANOVA followed by Bonferroni post-test. *p<0,05 vs. corresponding untreated cells, #p<0,05 vs. corresponding condition, $p<0,05 vs. PE at 24h. GAPDH was used as loading control.

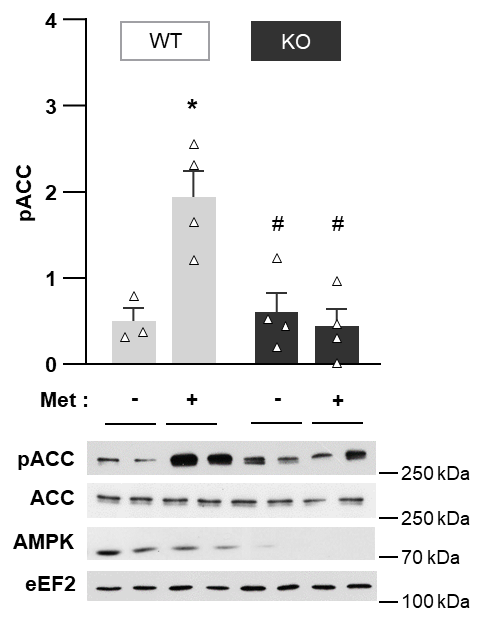

**Supplementary Figure S6: Metformin activates AMPK in WT but not AMPK alpha 2 KO mice**. WT and AMPK alpha2 KO mice were treated for 48 h with metformin (200mg/kg/d) in drinking water. Representative immunoblot of AMPK, ACC and ACC^Ser79^ phosphorylation in mouse hearts. *N*=3-4. Data are mean ± s.e.m and were analysed using Two-way ANOVA followed by Bonferroni post-test. **p*<0,05 vs. Untreated mice, # *p*<0,05 vs. WT mice treated with metformin.

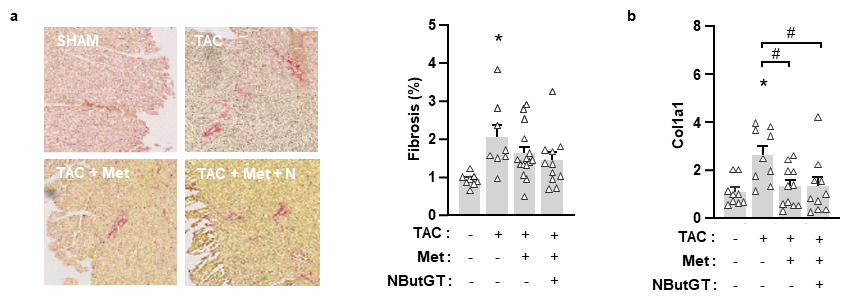

**Supplementary Figure S7: Metformin does not alter cardiac fibrosis *in vivo.*** WT mice were treated with or without metformin (met, 200 mg/kg/d) in the presence or absence of NButGT (50 mg/kg/d) for 3 more weeks. **a** Representative images and quantification of cardiac fibrosis evaluated after Sirius Red staining in WT mouse hearts *N*=8-12. **b** Quantification of Col1a1 expression *N*=8-12. Data are mean ± s.e.m and were analysed using one-way ANOVA followed by Bonferroni post-test in **p*<0,05 vs. corresponding SHAM mice.

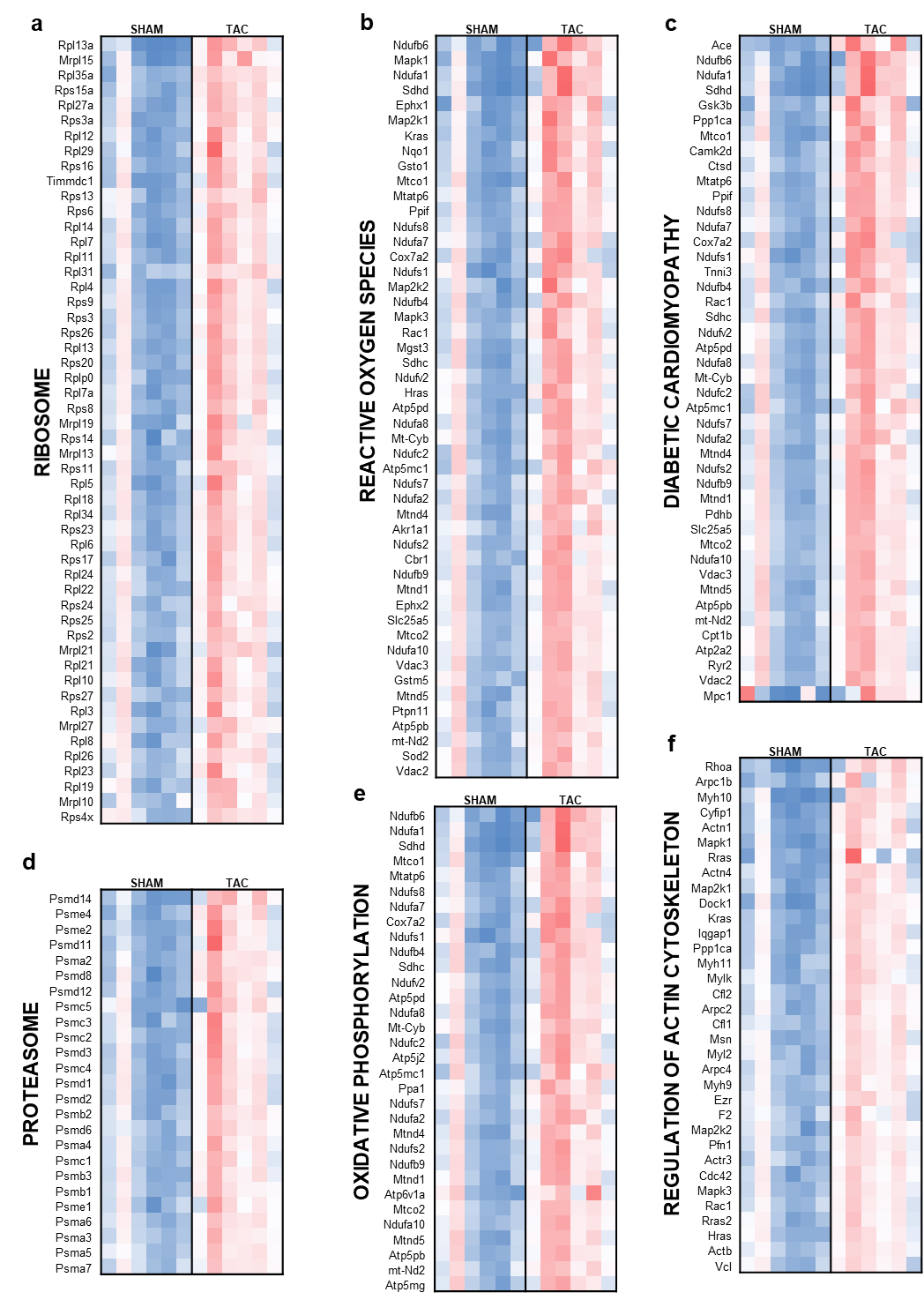

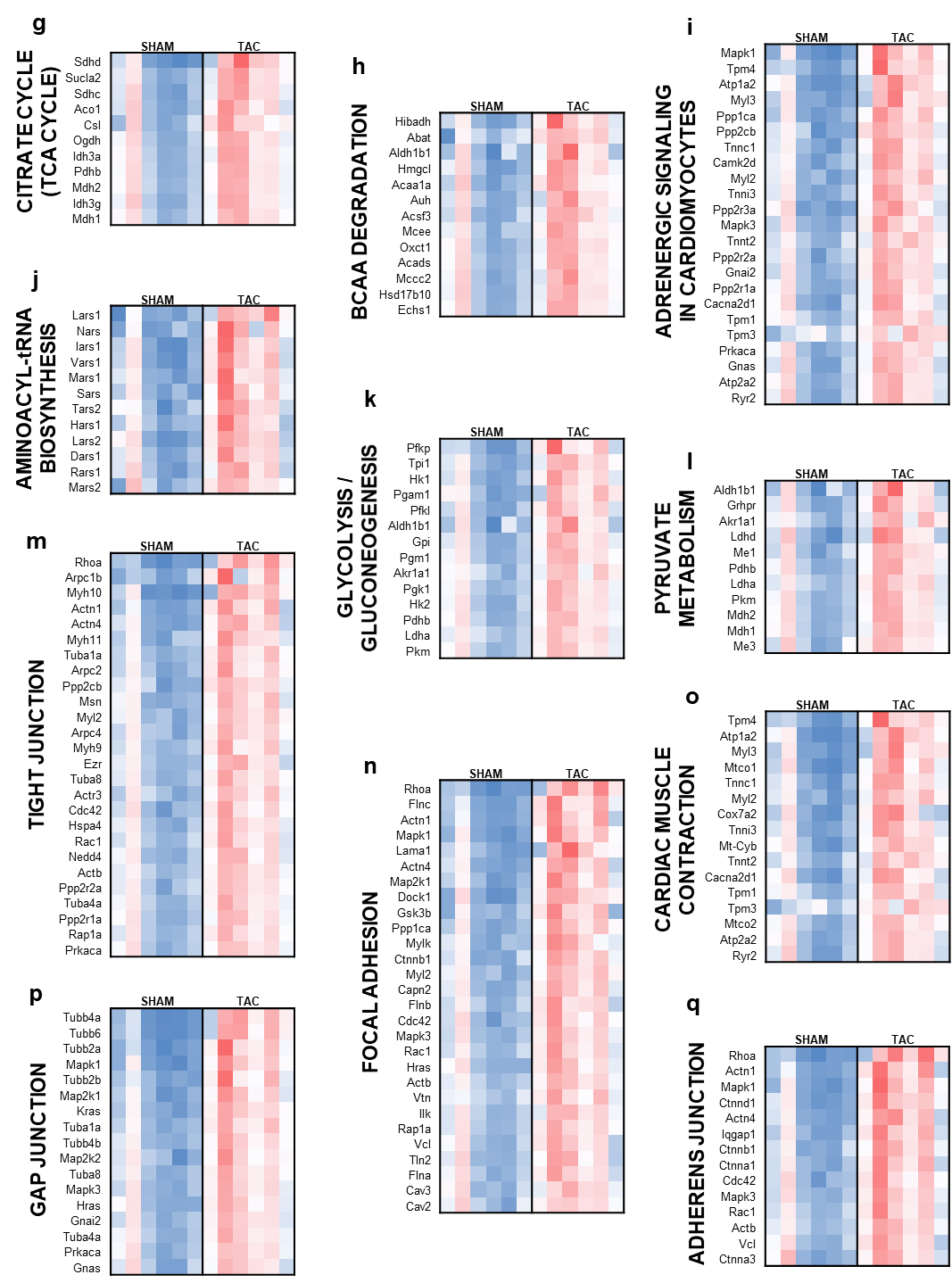

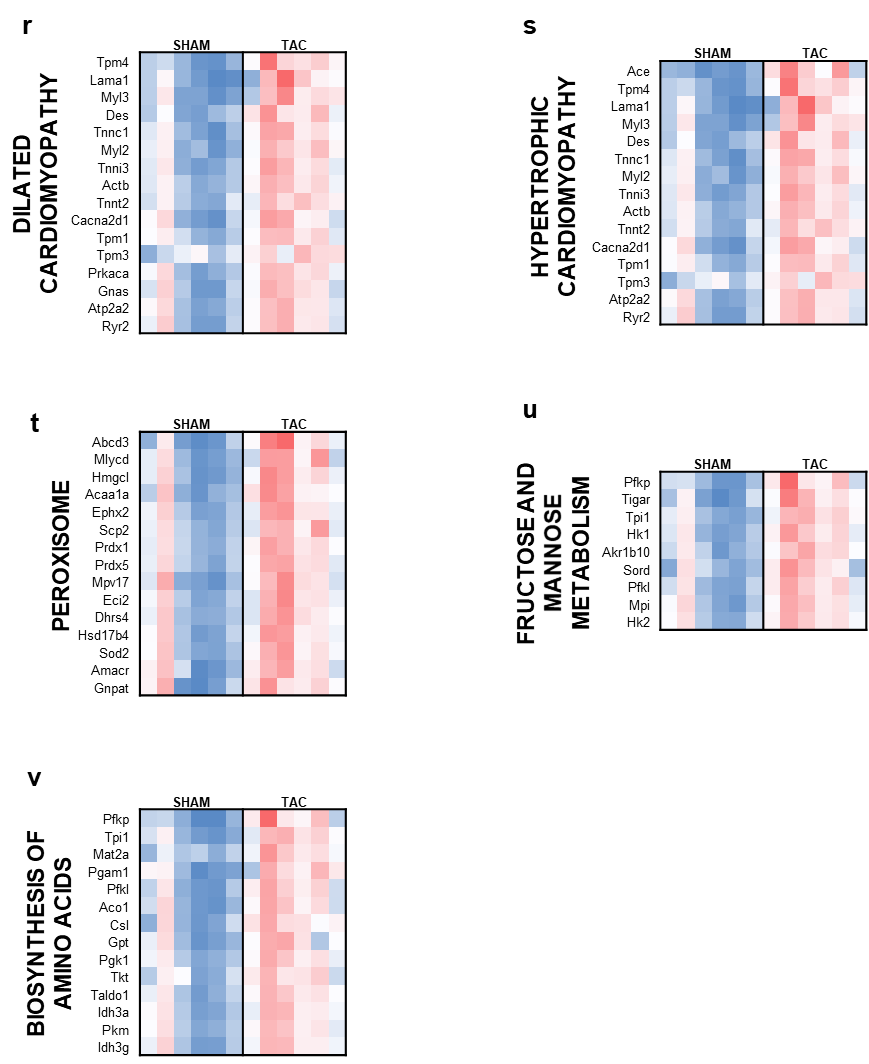

**Figure S8: Heat maps of O-GlcNAcylated proteins differentially expressed between SHAM and TAC mice.** Functional enrichment analysis of over-represented KEGG pathways was used to generate heat maps. Pathways related to: **a** ribosome, **b** reactive oxygen species, **c** diabetic cardiomyopathy, **d** proteasome, **e** oxidative phosphorylation, **f** regulation of actin cytoskeleton, **g** citrate cycle (TCA cycle), **h** BCCA degradation, **i** adrenergic signalling in cardiomyocytes, **j** aminoacyl-tRNA biosynthesis, **k** glycolysis/gluconeogenesis, **l** pyruvate metabolism, **m** tight junction, **n** focal adhesion, **o** cardiac muscle contraction, **p** gap junction, **q** adherens junction, **r** dilated cardiomyopathy, **s** hypertrophic cardiomyopathy, **t** peroxisome, **u** fructose and mannose metabolism, **v** biosynthesis of amino acids. Blue-to-red scale indicates low-to-high proteins expression levels (*p* < 0.05).

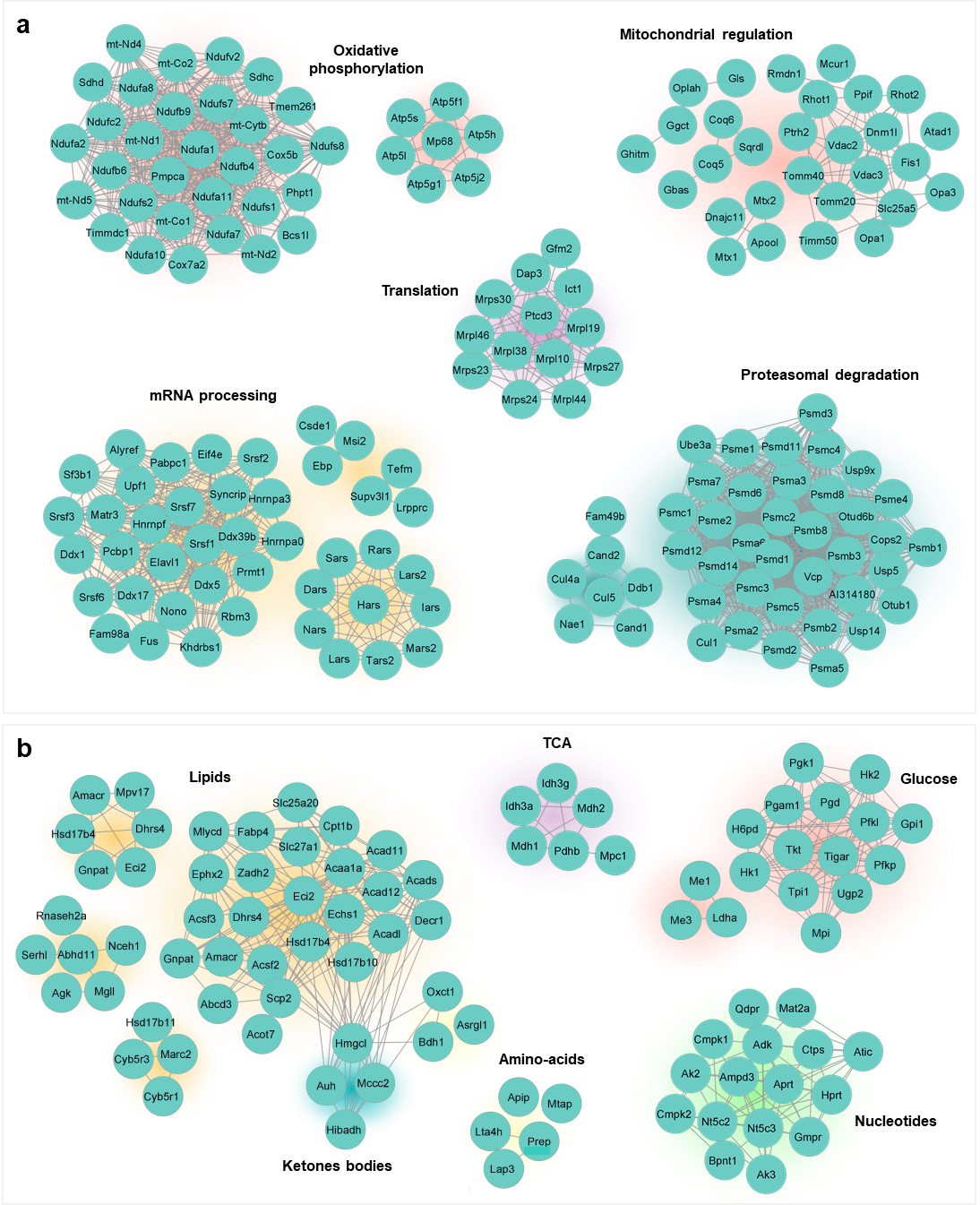

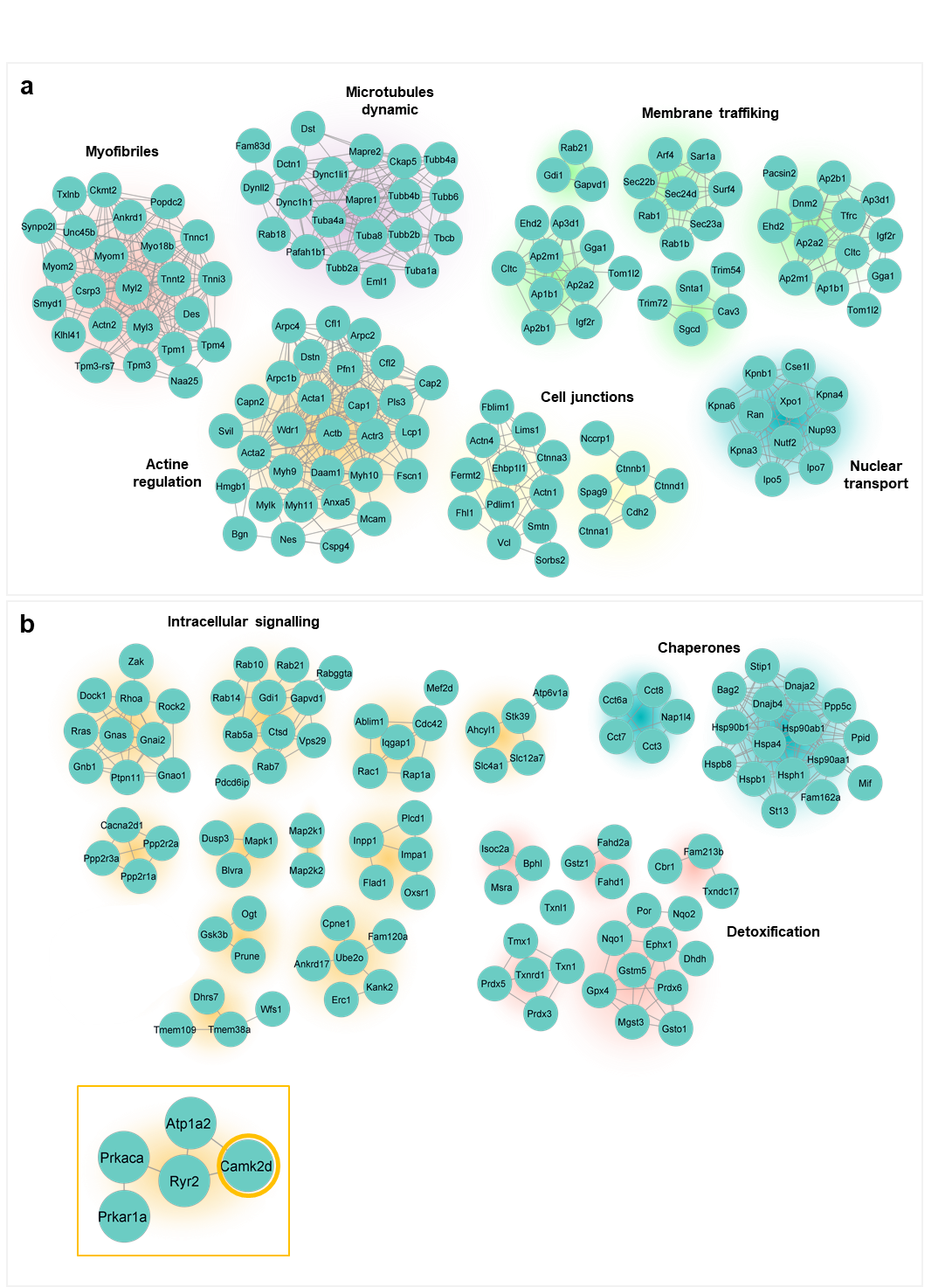

**Figure S9: Characterization of cardiac proteins displaying increased *O*-GlcNAcylation in response to TAC: Complete data set.** High confidence (interaction score > 0.7 based on default active interaction sources) STRING network of cardiac proteins displaying significantly increased *O*-GlcNAcylation 10 days post- TAC (q < 0.05). Clustering was performed with the Markov Cluster (MCL) algorithm with a granular parameter set at 3. The Auto- annotate function of Cytoscape was used to identify pathways/processes corresponding to these clusters based on Stringdb descriptions and GO annotations. The major cluster of cytoplasmic translation was removed because of space constraints.

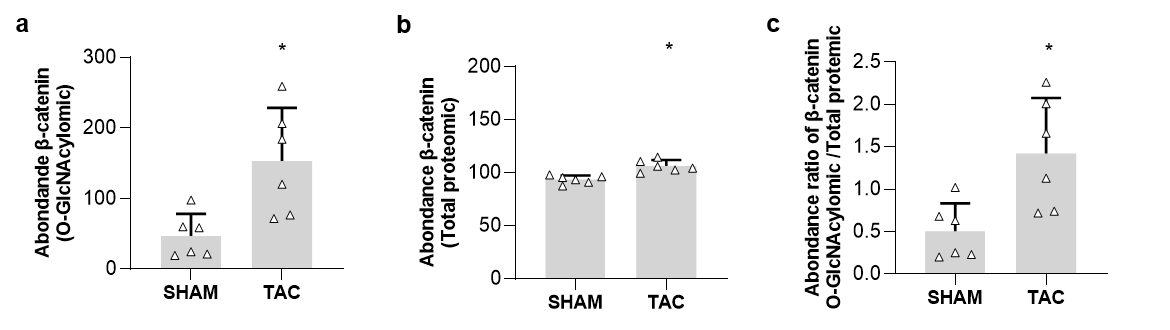
**Figure S10: Pressure overload increases the ratio of O-GlcNAc-enriched to total β-catenin in mouse hearts.** We quantified β-catenin (encoded by *Ctnnb1*) by LC–MS/MS in hearts from SHAM and TAC mice for 10 days. **a**, Relative abundance of β-catenin in the O-GlcNAc-enriched fraction. **b**, Relative abundance of β-catenin in the total cardiac proteome. **c**, Ratio of the signals in **a** and **b** for each heart. *N* = 6 per group. Data are mean ± s.e.m and were analysed using two-sided unpaired Student’s *t*-tests without adjustment for multiple comparisons. For **a**, the proteome-wide analysis of log_2_-transformed abundances using limma yielded a Benjamini–Hochberg-adjusted *P*<0,05.

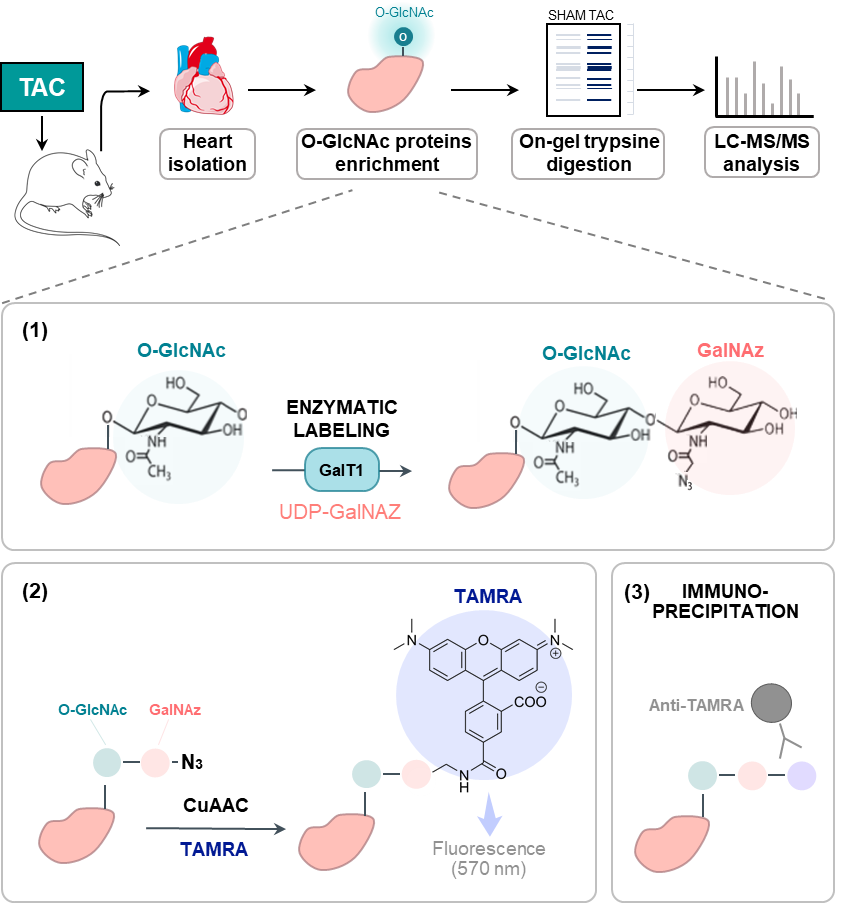

**Supplementary Figure S11: Schematic representation of *O*-GlcNAcylomic protocol.** Following heart isolation, proteins were denatured, and *O*-GlcNAc proteins were incubated with UDP-GalNAz in the presence of the mutated GalT1 (Y289L) enzyme (1). Labelled *O*-GlcNAc groups with GalNAz were then coupled to TAMRA through the copper-catalysed alkyne-azide cycloaddition (CuAAC) (2). *O*-GlcNAc-modified proteins were then recovered by immunoprecipitation using an anti-TAMRA antibody (3). Immunoprecipitates were resolved by electrophoresis. Gels were finally cut into pieces of equal size, in- gel digested with trypsin and further processed for proteomics analysis.
